# Genome-wide mapping of common fragile sites in neural precursor cells highlights genes in neuropathologies and brain tumorigenesis

**DOI:** 10.64898/2026.12.28.777104

**Authors:** Aurélie Masson, Théo Baret, Stéphane Koundrioukoff, Sandrine Adiba, Thomas Rios, Kamal Bouhali, Mikaëlle Bocel, Michelle Debatisse, Gabriel Matos Rodrigues, Marie-Noëlle Prioleau

## Abstract

Previous studies of replication stress in neural precursor cells (NPCs) have identified recurrent sites of DNA double-strand breaks that share key features of common fragile sites (CFSs). Moreover, neurons from healthy human brains exhibit substantial genomic diversity, including recurrent deletions within CFSs, suggesting that fragile regions may contribute to genome variation in the human brain. Here, we systematically mapped candidate CFSs in proliferating human NPCs by inducing aphidicolin-mediated replication stress in cerebral organoids. We integrated established features of CFSs into a machine-learning framework to rank genes genome-wide according to their likelihood of harboring fragile sites. The top 200 candidates showed significant overlap with previously identified hotspots of recurrent DNA breaks and with large-scale deletions detected in human post-mortem neurons. Notably, these candidates were enriched in genes implicated in neuropsychiatric disorders and included multiple tumor suppressor genes. Structural variant analysis following 40 days of organoid development further demonstrated that these fragile regions contribute to genomic instability during human neural development. Together, our findings establish a genome-wide landscape of replication-sensitive regions in human NPCs and reveal a potential link between CFS-associated genomic instability, neuronal genome diversity, and human brain disease.

## INTRODUCTION

Accurate replication of the entire genome during development is essential and relies on a tightly regulated spatiotemporal replication program coordinated with robust DNA damage response pathways. The importance of this coordination is underscored by numerous inherited human syndromes associated with defective DNA damage responses, which collectively reveal an exceptional sensitivity of the nervous system to genomic instability (McKinnon 2017). During neurogenesis, neural progenitor cells (NPCs) undergo rapid proliferation, a process that markedly increases the risk of replication stress, defined as the slowing or stalling of replication forks (Zeman et Cimprich 2014). Because replication stress is a major source of DNA damage, this proliferative window can have long-lasting effects on neural development.

In response to mild replication stress, cells can maintain overall replication rates by activating a large pool of dormant replication origins through a compensatory mechanism. However, certain genomic regions, known as common fragile sites (CFSs), consistently exhibit chromosome breaks during metaphase, reflecting persistent replication difficulties (Debatisse et Rosselli 2019; Durkin et Glover 2007). Consequently, CFSs represent prominent hotspots of genomic instability and are implicated in chromosomal abnormalities associated with a range of human diseases, including cancer and neurodevelopmental disorders (Glover et al. 2017; McKinnon 2017).

Several mechanisms have been proposed to account for the instability of CFSs, most of which converge on the idea that these regions replicate late in S phase and experience further delays under replication stress. As a result, CFSs frequently remain under-replicated upon entry into mitosis. A recent genome-wide study identified CFSs in human lymphoblasts by detecting under-replicated genomic regions following treatment with low doses of aphidicolin (APH), a B-family-type DNA polymerase inhibitor commonly used to induce CFS instability *in vitro* (Brison et al. 2019). This analysis revealed that most delayed replication loci reside within large genes or clusters of adjacent genes that form extended transcriptional domains. A subset of these loci overlapped with previously characterized CFSs, as validated by extensive G-banding and high-resolution fluorescence in situ hybridization (FISH) on metaphase spreads. The genome-wide approach demonstrated high sensitivity and enabled the identification of novel candidate sites. Notably, selective inhibition of transcription during S phase did not suppress aphidicolin-induced chromosome breaks at CFSs, arguing against transcription–replication conflicts as the primary cause of CFS instability. Instead, these findings support a model in which a low density of replication initiation events within large genes underlies their fragility (Letessier et al. 2011; Brison et al. 2019; Blin et al. 2018; Mandelbrojt et al. 2026).

Aphidicolin-induced fragile sites have also been mapped genome-wide in mouse NPCs and, to a lesser extent, in human NPCs (Wei et al. 2016, 2018; Corazzi et al. 2024; M. Wang et al. 2020). In these studies, recurrent DNA break clusters (RDCs) were identified using ligation-mediated detection of double-strand breaks (DSBs) generated by exogenous nucleases such as CRISPR/Cas9 or I-SceI in XRCC4- and p53-deficient cells. Most RDCs localize to large (>100 kb), actively transcribed genes that replicate late in S phase, revealing striking similarities to CFSs characterized in lymphoblasts. In addition, neuronal genomes have been shown to exhibit substantial somatic mosaicism, including frequent copy number variations (CNVs) (Sun et al. 2024; McConnell et al. 2013). Single-cell sequencing analyses of neurons from neurotypical individuals revealed that approximately 11% harbor at least one megabase-scale deletion, and ∼2% display an aberrant karyotype (Sun et al. 2024). Importantly, deletion breakpoints are preferentially enriched within long genes, further suggesting a mechanistic link to CFSs.

In this study, we sought to map genome-wide common fragile sites (CFSs) in human NPCs using human cerebral organoids, a model that closely recapitulates key aspects of human brain development (Lancaster et Knoblich 2014; Lancaster et al. 2013). We tested the hypothesis that replication stress during neurodevelopment contributes to somatic genomic diversity in neurons and, when excessive, may predispose to neurodevelopmental disorders or brain tumorigenesis. To this end, we optimized aphidicolin treatment to induce under-replicated regions and identify loci that remain incompletely replicated under replication stress in this system. Using a machine learning–based approach, we defined a set of 200 CFSs. Notably, these CFSs significantly overlap with previously identified RDCs in both human and mouse NPCs (Wei et al. 2016, 2018; Corazzi et al. 2024; M. Wang et al. 2020), as well as with large deletions observed in human post-mortem neurons (Sun et al. 2024), supporting the notion that these regions are intrinsically vulnerable during human brain development. Furthermore, the enrichment of genes associated with neuropsychiatric disorders within the CFS dataset suggests that this catalog includes novel candidate loci relevant to the pathogenesis of neurological disease.

## RESULTS

### Determination of optimal conditions to induce under-replicated regions in cerebral organoids upon aphidicolin treatment

To our knowledge, aphidicolin (APH) has not been used in human cerebral organoids to evaluate the effects of a moderate replicative stress on genome stability. Therefore, we first sought to determine the optimal concentration required to induce a significant delay in DNA replication at common fragile sites (CFSs). To this end, we treated cerebral organoids with a range of APH concentrations (0.2–0.6 µM) for 16 hours and assessed their impact on DNA synthesis (Fig. 1A & B). DNA replication was monitored by labeling cells with EdU, a thymidine analogue, for 30 minutes, followed by biparametric flow cytometry analysis using FxCycle Violet as a DNA dye. Starting at 0.2 µM APH, all cells exhibited reduced EdU incorporation, with a modest further decrease observed at higher concentrations (Fig. 1B).

**Figure 1.**
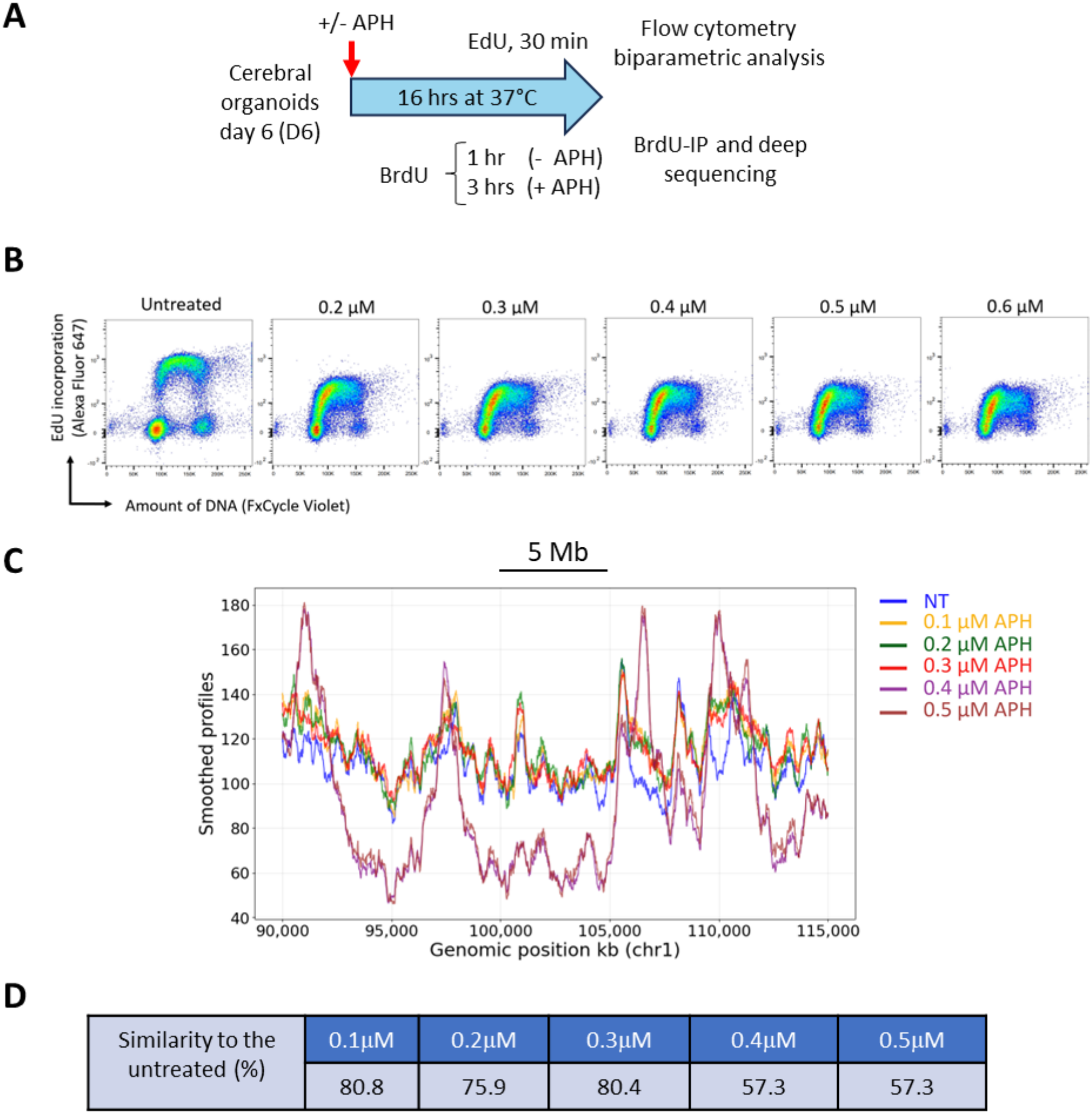
Genome-wide mapping of aphidicolin-induced under-replicated regions (URRs). **(A)** Schematic representation of cerebral organoid treatment and experimental workflow. Cerebral organoids were cultured according to the STEMCELL Technologies protocol and treated with the indicated concentrations of aphidicolin (APH) at day 6 (D6) for 16 h. Untreated organoids were maintained in the absence of aphidicolin (NT). EdU was added for 30 min immediately before flow cytometry analysis. For nascent DNA profiling, BrdU was added for 1 h to untreated organoids (-APH) and for 3 h to aphidicolin-treated organoids (+APH) before harvesting. **(B)** Flow cytometry analysis of day 7 organoids treated with increasing concentrations of aphidicolin. Nascent DNA was labeled with EdU and detected by Click-iT chemistry, while total DNA was stained with FxCycle Violet. **(C)** Smoothed BrdU profiles across chr1:90,000,000–115,000,000 in untreated (NT, blue) and aphidicolin-treated organoids (0.1 µM, yellow; 0.2 µM, green; 0.3 µM, red; 0.4 µM, purple; 0.5 µM, brown). Experiments were performed four times for NT and twice for each aphidicolin concentration, except for 0.2 µM (n = 1). Replicates were merged after confirming the consistency of the profiles. **(D)** Summary table showing the similarity between the NT and the different aphidicolin treatment conditions for the BrdU profiles.

In addition, APH treatment led to an accumulation of cells in early and mid-S phase, accompanied by a reduction in the G1 and G2 populations compared with untreated controls (Fig. 1B and Supplementary Fig. 1A). These results indicate that APH treatment affects all cells within cerebral organoids and that all tested concentrations impair replication fork progression. To identify the minimal APH concentration capable of inducing a significant delay in replication timing at CFSs, we next analyzed genome-wide profiles of nascent DNA synthesis in cerebral organoids treated with increasing doses of APH. Nascent DNA was labeled with BrdU for 1 hour in untreated organoids and for 3 hours in APH-treated organoids as previously done in lymphoblasts (Brison et al. 2019). The DNA was extracted, fragmented, immunoprecipitated using BrdU-specific antibodies, and processed for library preparation and sequencing (Fig. 1A). Genome-wide replication profiles revealed that untreated organoids and those treated with 0.1, 0.2, or 0.3 µM APH displayed highly similar replication patterns. In contrast, organoids treated with 0.4 or 0.5 µM APH exhibited markedly altered profiles, characterized by the presence of under-replicated and over-replicated regions (Fig. 1C). Quantitative comparison of each condition with the untreated profile across the genome showed that profiles obtained with 0.1–0.3 µM APH retained 75–80% similarity to the untreated condition, whereas profiles from 0.4–0.5 µM APH showed only ∼57% similarity (Fig. 1D). Based on these observations, we concluded that 0.4 µM APH administered for 16 hours represents the minimal concentration required to induce a detectable replication delay in specific genomic regions of cerebral organoids between day 6 and day 7 of differentiation. This concentration falls within the range previously used to map CFSs in NPCs (Wei et al. 2016, 2018; Corazzi et al. 2024; M. Wang et al. 2020), and we therefore selected it for all subsequent experiments.

### Cerebral organoids exposed to APH-induced replication stress for 16 hours develop normally until day 40

To assess whether the selected APH treatment was compatible with normal human cerebral organoid development, we compared the developmental progression of APH-treated organoids with that of untreated organoids until day 40. We made two independent experiments and observed twice that although APH-treated organoids grow regularly and look similar, but they tend to be smaller from day 31 (Supplementary Fig. 1B & C). To analyze in more detail the differences induced by APH-treatment, we analyzed immuno-stained sections of organoids at stages D7, D10, D20, D31 and D40 for SOX2 (an NPC marker), PH3 (phospho-histone 3 (ser10), a mitotic cell marker), and HuC/D (a neuron marker). We also performed staining for CTIP2 (a marker for deep-layer neurons that normally appears at day 40), and SATB2 (a marker for superficial-layer neurons that normally appears at day 60), in D31 and D40 organoids. We also quantified the proportion of pyknotic nuclei, which are a marker of cell death, at each time point. Firstly, we observed that the organoids developed as expected. Rosette-like structures appeared at D10 and remained present until D40. NPCs (SOX2-positive cells) formed the rosette-like structures. Mitotic cells (PH3-positive cells) were found at the centre of the rosette-like structures. Neurons (HUC/D-positive cells) were found outside the rosette-like structures (Fig. 2A & Supplementary Fig 2A & B). We observed that NT and APH-treated organoids were similar in terms of the proportion of NPCs and mitotic cells from D7 to D40, with the exception for D7, where APH-treated organoids present a slight but significant increase in the proportion of NPCs compared to the NT (more HUC/D positive cells; ∼1,57% in APH vs ∼0.37% in NT) (Fig. 2B), and an increased apoptosis (more pyknotic cells; ∼1.7% in APH vs ∼0.7% in NT compared to NT organoids) (Fig. 2C). No significant differences in maturation were observed from D10 onwards (Fig. 2B & C). These results suggest that organoids treated with APH globally develop well over time compared to the control. Regarding the composition of cortical neuron subtypes, we observed that approximately 15-17% of neurons were positive for CTIP2 in D31 and D40 NT and APH-treated organoids. As expected, given that it is supposed to appear from D60, we observed a low percentage of SATB2-positive cells for both stages. The percentage of pyknotic cells is extremely low and comparable between NT and APH, which confirms that cell viability remains largely unaffected at these stages (Fig 2C and Supplementary Fig. 2C & D). Therefore, the smaller size of organoids treated with APH cannot be explained by an earlier differentiation. However, for many differentiations, we counted the cells after dissociating the organoids at D7 and found that, most of the time, APH-treated organoids contained fewer cells than control organoids due to a slowdown of S-phase, as expected (Supplementary Fig 2E). The difference in size at later stages could be linked to the difference in total cell number at D7. This difference is not distinguishable at this stage, but it could be amplified and become visible during development from D31 onwards. All these results suggest that treating organoids with 0.4 µM of APH for 16 hours between D6 and D7 does not impact the developmental program, even though organoid size is reduced.

**Figure 2.**
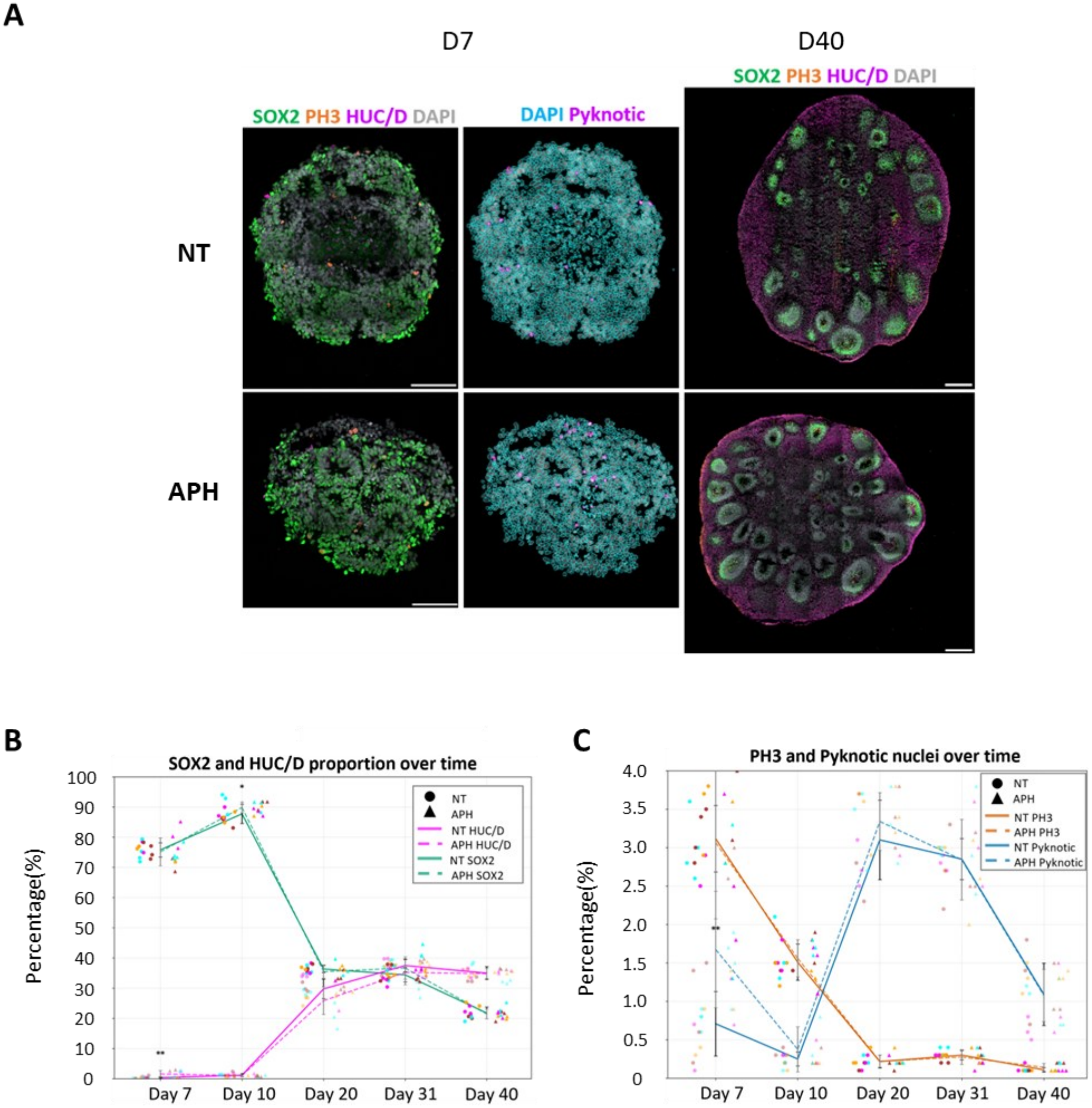
Aphidicolin-treated organoids develop normally up to day 40. **(A)** Representative images of day 7 (left and middle) and day 40 (right) organoids under untreated (top, NT) and aphidicolin-treated (bottom, APH) conditions. Day 7 and day 40 organoids were stained for neuronal precursor cells (SOX2, green), mitotic cells (PH3, orange), and neurons (HUC/D, magenta). The middle panels show DAPI-stained nuclei (blue) and pyknotic nuclei (magenta), identified by their round and intensely bright appearance. Scale bars, 100 µm for D7 organoids and 300 µm for D40 organoids. **(B)** Temporal expression of SOX2 (green) and HUC/D (magenta) from day 7 to day 40. Solid lines represent untreated (NT) organoids, and dashed lines represent aphidicolin-treated (APH) organoids. **(C)** Temporal evolution of PH3-positive (orange) and pyknotic (blue) nuclei from day 7 to day 40. The proportion of pyknotic nuclei was quantified as an indicator of cell death. Solid lines represent untreated (NT) organoids, and dashed lines represent aphidicolin-treated (APH) organoids.

### Identification of an initial set of potential common fragile sites in day 7 cerebral organoids

Based on earlier genome-wide studies in lymphocytes, we applied four criteria to identify an initial set of potential CFSs (pCFSs): (1) the presence of a long gene (>200 kb), (2) active transcription, (3) late replication timing, and (4) the occurrence of under-replicated regions (URRs) upon aphidicolin (APH) treatment (Brison et al. 2019). As described above, we generated genome-wide profiles of nascent DNA synthesis from untreated cerebral organoids and organoids treated with 0.4 µM APH. To identify URRs, we calculated the log2 ratio of read counts in APH-treated versus untreated samples in the BrdU-seq experiment and generated profiles using 10-kb genomic windows. This analysis revealed large genomic domains exhibiting pronounced under-replication (Fig. 3A). To systematically identify the most significant URRs and to curtail noise, we applied a Gaussian Hidden Markov Model (GHMM) with stringent parameters (≥50 kb, ≥99% state probability, ≥1.5 SD). Replication timing and transcriptional activity were analyzed in untreated day 7 cerebral organoids using Repli-Seq and nascent RNA labeling with EU, respectively (Fig. 3A). Interestingly, among the 87 under-replicated, long and late genes, 97% (84 genes) were transcribed whereas only 63% were transcribed among long and late genes without overlapping under-replicated regions (Fisher’s exact test, p = 4.5 x 10^−13^; Fig. 3B). Therefore, in cerebral organoids, under-replication found in long and late-replicating genes is correlated with active transcription, which is consistent with the hypothesis that transcription-induced depletion of initiation events contributes to under-replication (Letessier et al. 2011; Brison et al. 2019; Blin et al. 2018; Mandelbrojt et al. 2026). In our newly identified pCFSs, URRs were frequently located near the center, consistent with current models of CFS formation in which replication initiation is depleted within gene bodies, and replication relies on initiation zones located in the flanking regions (Fig. 3C). Application of the four criteria defined previously yielded an initial dataset of 84 pCFSs (Fig. 4A).

**Figure 3.**
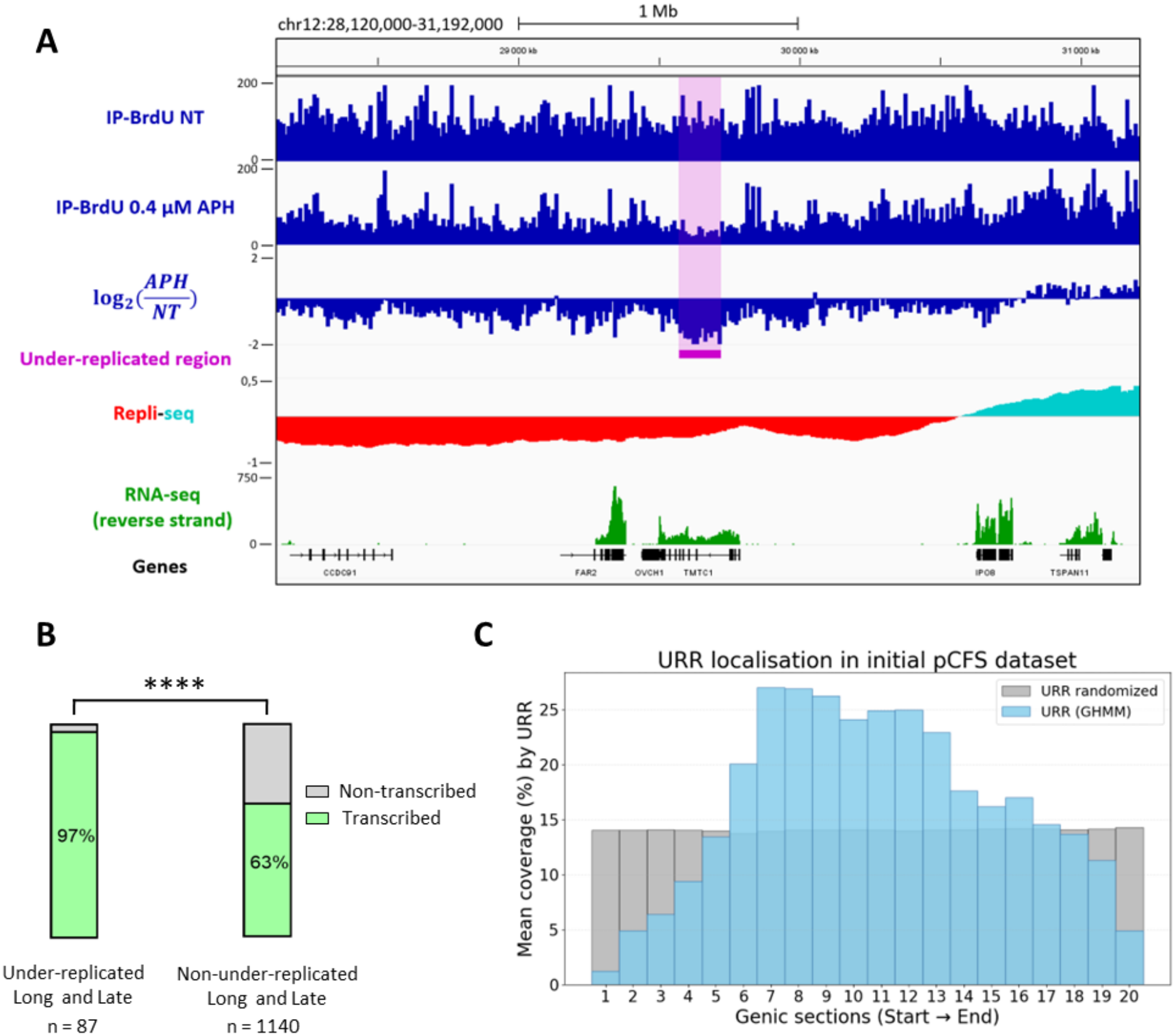
Identification of an initial set of potential common fragile sites (pCFSs) in human cerebral organoids. **(A)** Representative example of an initial pCFS at the *TMTC1* locus. IP-BrdU coverage and log₂(APH/NT) are shown in blue, with URRs identified by GHMM shown in purple. Repli-seq profiles are shown in red for late-replicating regions and light blue for early-replicating regions. Nascent RNA-seq signal on the reverse strand is shown in green, and gene annotations are shown in black. *TMTC1* meets all four criteria used to define pCFSs: gene length > 200 kb, transcriptional activity, presence of a URR, and late replication during S phase. **(B)** Stacked bar charts showing the proportion of transcribed (green) and non-transcribed (grey) genes among long, late-replicating genes. Genes classified as under-replicated (n = 87, left) are compared with those that are not under-replicated (n = 1,140, right). Fisher’s exact test, p < 0.0001. **(C)** Localization of URRs identified by GHMM across the gene bodies of the initial pCFSs. Each gene was divided into 20 equally sized bins from the transcription start site to the transcription end site. The histogram shows the mean URR coverage in each bin across the initial pCFS set (n = 84, blue) compared with a Monte Carlo randomized control (1,000 iterations), in which each URR was randomly repositioned within its corresponding gene body (grey).

**Figure 4.**
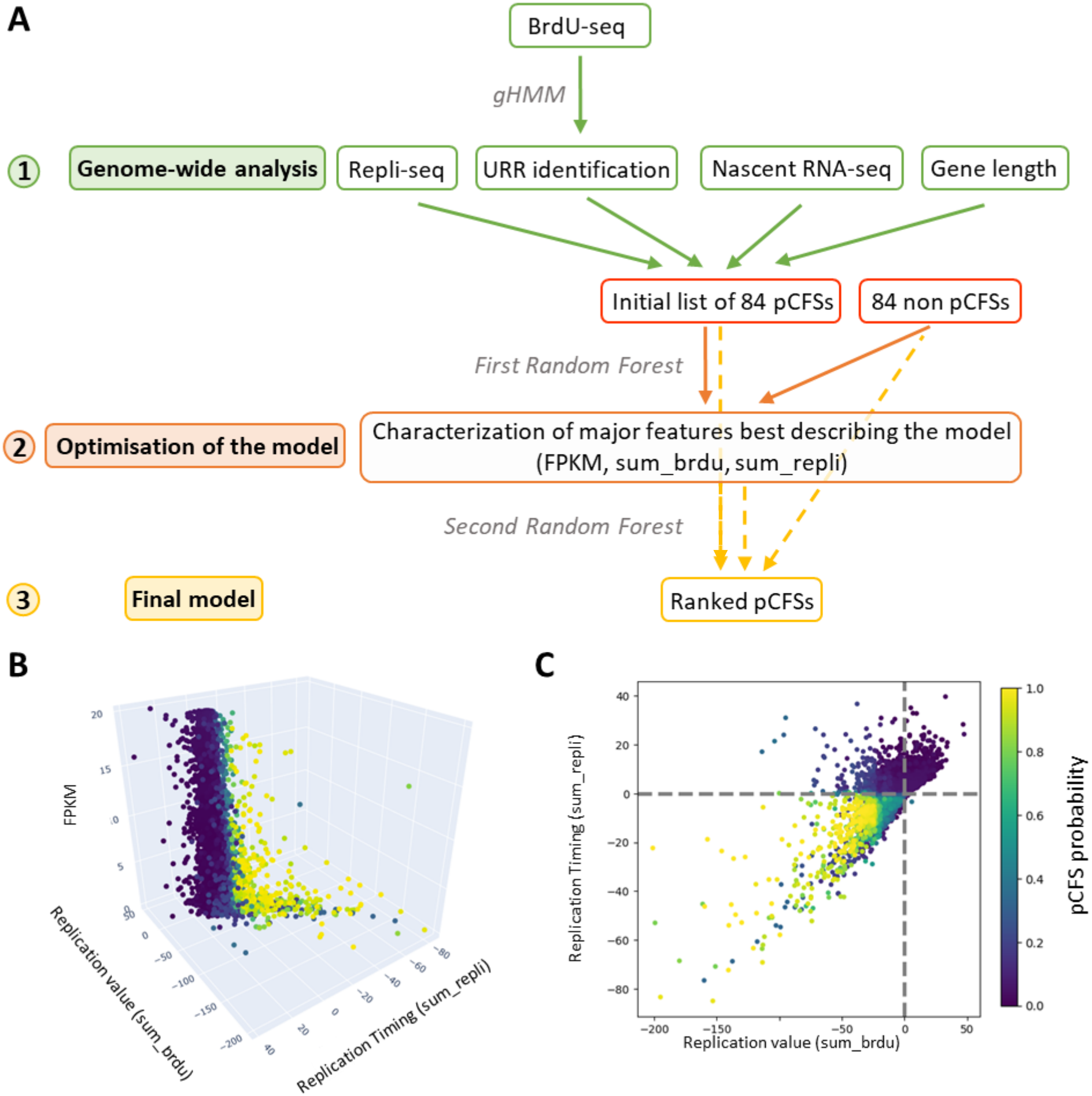
Schematic representation of the procedure used to generate the final ranked list of pCFSs. **(A)** Genome-wide analyses were first performed on day 7 cerebral organoids. Newly synthesized DNA was sequenced (BrdU-seq) in organoids cultured with or without aphidicolin (APH). Under-replicated regions (URRs) induced by APH were identified using a Gaussian Hidden Markov Model (GHMM). Replication timing and transcriptional activity were assessed by Repli-seq and nascent RNA-seq, respectively. An initial set of 84 potential CFSs (pCFSs) was defined based on four criteria: gene length > 200 kb, active transcription, late replication, and the presence of a URR (1). A Random Forest classifier was then trained using the initial set of 84 pCFSs and 91 non-pCFS genes to identify the most informative features. Three features were found to be both sufficient and highly informative: the cumulative replication timing signal across the merged profiles of the four Repli-seq phases (sum_repli), the cumulative BrdU signal across the gene body (sum_brdu), and gene expression level (FPKM) (2). The final Random Forest model was trained using these three features (FPKM, sum_brdu, and sum_repli) and the same sets of 84 pCFSs and 91 non-pCFS genes. The model generated a ranked list of genes according to their predicted probability of being a CFS (3). **(B)** 3D scatter plot of all expressed genes according to FPKM, replication timing (sum_repli), and replication value (sum_brdu). FPKM values were obtained from nascent RNA-seq and truncated at 20 for visualization. **(C)** 2D scatter plot of replication timing (sum_repli) versus replication value (sum_brdu). For panels (B) and (C), the predicted pCFS probability is represented by a color gradient from dark blue (0) to yellow (1).

### Machine learning–based ranking of potential common fragile sites in human cerebral organoids

We developed a machine learning–based approach to generate a ranked list of potential common fragile sites (pCFSs) in human cerebral organoids by prioritizing candidate genes according to their likelihood of being bona fide CFSs. A Random Forest classifier was implemented. The model was trained using the 84 initial pCFSs identified above as the positive class and a set of 91 genes that did not satisfy the four pCFS criteria as the negative class (Fig. 4A). To ensure heterogeneity within the negative class and to avoid bias toward a specific exclusion criterion, negative genes were drawn from every combination of unmet criteria, with at most seven genes each. A broad set of features was engineered to enable the model to identify the most informative parameters for pCFS classification (for more details, see Methods). An initial Random Forest model identified three key features with the highest Mean Decrease Impurity (MDI): the cumulative replication timing signal across the four Repli-Seq phases (sum_repli), the cumulative BrdU-seq signal across the gene body (sum_brdu), and gene expression level (FPKM) (Supplementary Fig. 3A). The third-ranked feature min_brdu was excluded to maintain a parsimonious design with one representative feature per independent biological signal, as it derives from the same BrdU-seq experiments as sum_brdu. Gene length was not retained among the most informative features, likely because it is strongly correlated with under-replication (r = −0.95 with sum_brdu) (Supplementary Fig. 3B). A second Random Forest model was therefore trained using only these three features (Fig. 4A). Model performance was assessed by five-fold cross-validation with feature selection repeated within each training fold, yielding high precision (0.914 ± 0.042 and 0.928 ± 0.046) and recall (0.933 ± 0.042 and 0.905 ± 0.047) for the non-pCFS and pCFS classes, respectively. The classifier also achieved a mean area under the receiver operating characteristic curve (AUC) of 0.956 ± 0.032 (Supplementary Fig. 4A). In a Leave-One-Chromosome-Out (LOCO) analysis (n = 14 chromosomes), the median AUC was 0.99 (range 0.77-1.00; pooled AUC = 0.965), indicating that performance was not solely driven by spatial autocorrelation between neighboring genes. The final model was then applied to all annotated human genes to estimate their probability of being a CFS. 65 genes from the initial pCFS list were recovered among the 200 top-ranked candidates (77.4%), while additional long genes were also identified. This reflects the fact that the machine learning model relies on different metrics computed from the same datasets rather than the discrete thresholds and averaged values used to define the training dataset.

As expected, the highest-ranked pCFSs correspond to transcribed genes that are under-replicated upon APH treatment and replicate relatively late during S phase (Fig. 4B & C). We focused our analysis on the top 200 ranked pCFSs, which exhibit predicted CFS probabilities ranging from 1 to 0.936. To characterize the top-ranked genes, we compared their transcriptional activity and replication timing with those of long, transcribed genes that were not included in these lists. The top 200 CFSs display higher transcription levels than long, late-replicated transcribed non-pCFS genes, but lower levels than long, early-replicating transcribed genes (Fig. 5A). The top 200 CFSs are predominantly replicated in the S3 phase, whereas long transcribed genes are mainly replicated in S2 and S3 (Fig. 5B). Notably, the central regions of genes replicated later than their 5′ and 3′ ends (more S4 and less S2), consistent with a model in which replication initiation predominantly occurs in flanking regions (Fig. 5B). Collectively, these results indicate that the newly identified pCFSs in day 7 cerebral organoids share key features with CFSs previously mapped genome-wide in human lymphoblastoid JEFF cells (Brison et al. 2019).

**Figure 5.**
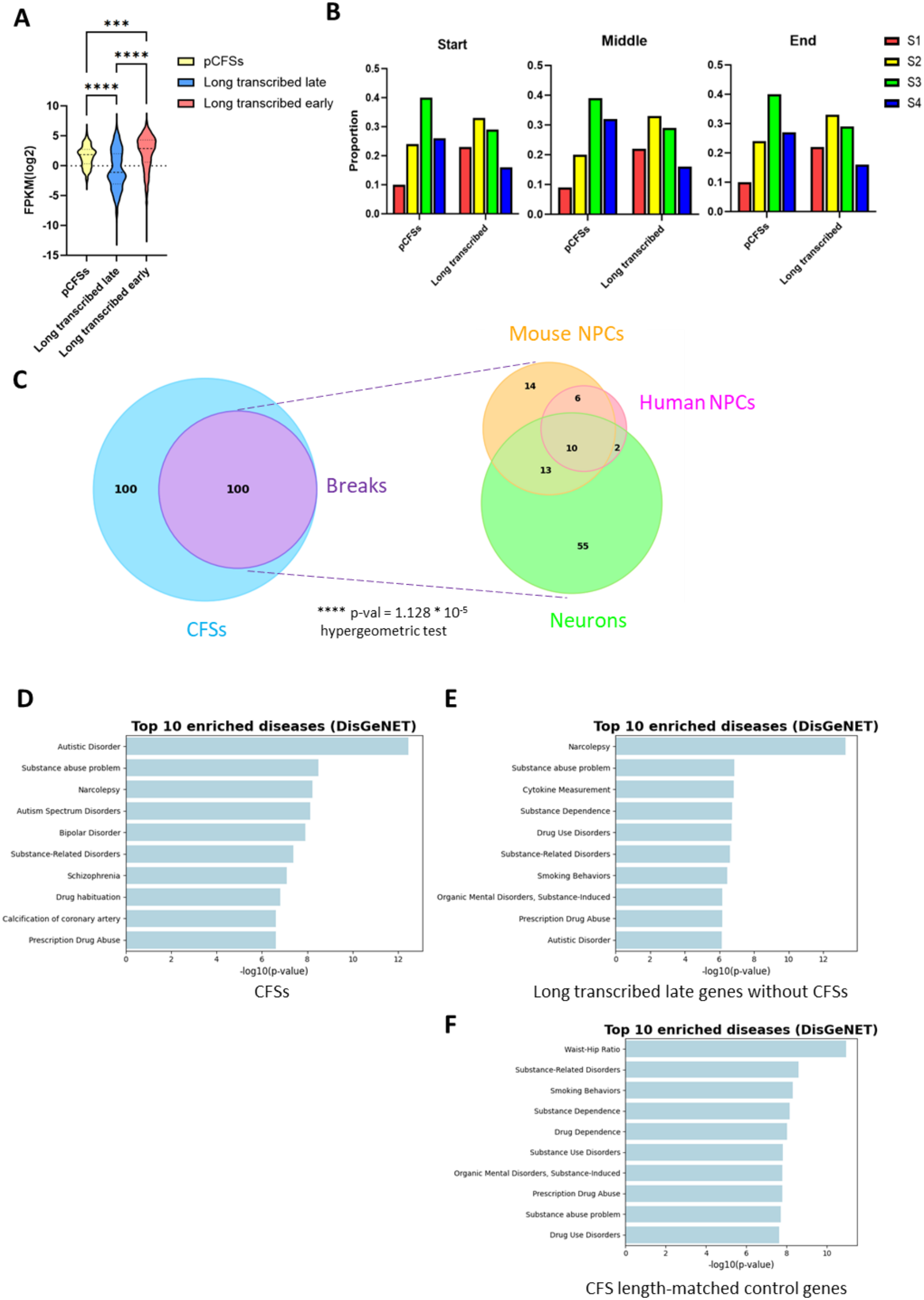
The top 200 CFSs (CFSs) overlap with previously mapped breakpoints and are enriched in genes associated with neurological disorders. (A) Comparison of transcriptional activity (log₂ FPKM) among the top 200 pCFSs (yellow), long, transcribed, late-replicating genes (blue), and long, transcribed, early-replicating genes (red). Genes were classified as transcribed (FPKM > 0), long (>200 kb), late-replicating (S3/S4), or early-replicating (S1/S2). Kruskal–Wallis test: ***, adjusted p < 0.001; ****, adjusted p < 0.0001. Top 200 pCFSs (n = 200), long, transcribed, late-replicating genes (n = 604), and long, transcribed, early-replicating genes (n = 824). **(B)** Replication timing across 100-kb flanking regions around the top 200 pCFSs compared with long, transcribed, non-CFS genes. Average replication timing was calculated over 100-kb windows centered on the start, middle, and end of each gene. Top 200 CFSs (n = 200) and long, transcribed, non-CFS genes (n = 1,428). **(C)** Venn diagrams showing the overlap between CFSs (top 200 pCFSs) and breakpoints mapped in mouse NPCs (Wei et al., 2016, 2018; Corazzi et al., 2024), human NPCs (Wang et al., 2020), and post-mortem human neurons (Sun et al., 2024). Left: intersections between CFS genes and genes overlapping at least one breakpoint are shown in purple. Right: distribution of genes overlapping breakpoints that are exclusive to mouse NPCs (orange), human NPCs (pink), or human neurons (green). Statistical significance was assessed using a one-sided hypergeometric test, restricted to long (> 200 kb) and transcribed (FPKM > 0) genes as the universe (n = 1626). **(D-F)** Enrichment of genes among CFSs and among long, transcribed, late-replicating genes that are not included in CFSs for terms associated with neurological disorders. The top 10 enriched terms identified using DisGeNET are shown for CFSs (D), long, transcribed, late-replicating genes not included in CFSs (n = 604) (E), and a set of 200 non-CFS genes individually length-matched to the 200 CFS (F), using all transcribed genes in day 7 organoids as the background. Enrichment p-values were calculated using Fisher’s exact test; colored bars indicate terms with p < 0.05.

Brison et al. used conventional cytogenetic analysis to map 59 fragile loci in the JEFF lymphoblastoid cell line, 39 of which had a breakage rate ≥1%. We applied the random forest model trained on cerebral organoids, without retraining, to Repli-seq, BrdU-seq, and RNA-seq data from lymphoblasts, using the same bioinformatics pipeline as in cerebral organoids. Compared with random gene sets matched for gene length, the top-ranked genes overlapped significantly more cytogenetic loci (Supplementary Fig. 5A). In particular, at least one of the top 200 predicted CFSs fell within 27 of the 39 loci (1.9-fold enrichment over the 15.6 ± 2.8 expected by chance, p < 0.0001), and the top 300 covered 33 of the 39 loci (1.7-fold, p < 0.0001). These results support our approach for predicting common fragile sites in cerebral organoids. We will therefore refer to the top 200 pCFSs as CFSs.

### Newly identified CFSs in cerebral organoids are enriched at previously mapped breakpoints in NPCs and in genes associated with neuronal disorders

To further validate our approach, we assessed whether the newly identified CFSs were enriched at genomic breakpoints previously mapped during neuronal development. Several studies have reported recurrent double-strand break clusters (RDCs) induced by aphidicolin (APH) in neural progenitor cells (NPCs), including analyses in human (M. Wang et al. 2020) and mouse systems (Wei et al. 2016, 2018; Corazzi et al. 2024), identifying 36 RDCs in human NPCs and 229 in mouse NPCs. Among the top 200 ranked CFSs, 43 overlapped RDCs identified in mouse NPCs, 18 overlapped RDCs identified in human NPCs, and 16 were common to both species (Fig. 5C). Altogether, 45 CFSs (22.5%) overlapped RDCs detected in either human or mouse NPCs.

In addition, a study analyzing post-mortem human neurons isolated from the prefrontal cortex (Sun et al. 2024) reported that approximately 11% of neurons harbored at least one megabase-scale copy number variation (CNV), predominantly deletions, and that ∼2% of neurons with CNVs were aneuploid. To identify naturally occurring breakpoints during human cerebral development, we extracted the genomic coordinates corresponding to the ends of each deletion. We found that 80 of the top 200 ranked CFSs (40%) strictly overlapped at least one such breakpoint (Fig. 5C). Overall, 100 of the top 200 CFSs (50%) overlapped breakpoints identified across all studies considered (Fig. 5C). We tested whether the 100 genes not identified in previous studies were, overall, ranked lower on the CFS list. Their overall ranking is similar to that of the 100 genes already identified (Supplementary Fig. 5B). This result suggests that our study provides a more comprehensive view of the genomic regions that may become vulnerable during brain development, and that the 100 previously unidentified genes are also potential candidates for these fragile regions.

We next examined whether genes located within the newly identified CFSs were associated with specific human pathologies. Disease enrichment analyses were performed on newly identified CFSs using the DisGeNET database, with all genes expressed in day 7 cerebral organoids used as the background set.

CFSs were significantly enriched for genes implicated in neuronal and neuropsychiatric disorders, including autistic disorder, bipolar disorder, and schizophrenia (Fig. 5D). As a control, we performed the same enrichment analysis on long, late-replicating, and transcribed genes that were not included in the top 200 CFSs. In this case, the most enriched terms were largely unrelated to neurological disorders, except for narcolepsy and autistic disorder. Notably, autistic disorder was significantly more prevalent among CFSs than among long, late-replicating transcribed genes (Fig. 5E). Because the top-ranked genes are longer than the background (median 480 vs 304 kb), we made a second control with a random set of 200 long transcribed genes matched for gene length (Fig. 5F). To further validate the enrichment of genes involved in autism, we tested for overlap with the genes present in the SFARI Gene database, restricting to categories 1 and 2, ‘high confidence’ and ‘strong candidate’, respectively. Of the 200 top-ranked CFS genes, 198 were long (length > 200 kb) and transcribed (FPKM > 0) and 58 of them (29.3%) were found in the SFARI database. Because the top-ranked genes are longer than the background (median 480 vs 304 kb) and SFARI genes tend to be long, we compared this number with 10,000 random sets of 198 long transcribed genes matched for gene length. These contained 40.1 ± 4.4 SFARI genes on average, corresponding to a 1.45-fold enrichment in the top-ranked genes (empirical p = 2 x 10^−4^; Supplementary Fig. 5C). Collectively, these results indicate that genes associated with newly identified CFSs are preferentially involved in neuronal pathologies, suggesting that replication stress during human brain development may increase the likelihood of deletions affecting genes critical for neuronal function, thereby contributing to neurodevelopmental disorders.

### Some CFSs are localized in tumor suppressor genes

Glioblastoma (GBM) is the most common type of brain cancer in adults. It is often fatal due to its invasive nature and resistance to treatment. Numerous chromosomal rearrangements, including duplications and deletions, have been identified in primary glioblastomas, suggesting that they may play a role in the development of these tumours (McLendon et al. 2008; Olsen et al. 2025). However, their origin remains a matter of debate. It has been suggested that stem cells in the adult brain may accumulate somatic mutations and become cancerous, or that dedifferentiation of specialised cells may play a role. The accumulation of deletions in tumor suppressor genes during brain development may increase susceptibility to developing a brain tumor later in life. We have identified a list of 18 tumor suppressor genes among our new list of CFSs, the majority of which have been identified in glioblastomas and four genes feature in the top 10 of our CFS rankings (Table 1) (D’Abaco et al. 2006; N. Liu et al. 2019; Qiao et al. 2019; Fanjul-Fernández et al. 2013; Scheck et Coons 1993; Xiangyi Chen et al. 2022; Shi et al. 2026; Yao et al. 2012; Foss-Skiftesvik et al. 2021; Martinez-Monleon et al. 2023; O’Neal et al. 2009; Takita et al. 2011; X. Wang et al. 2021; Rouland et al. 2021; Zheng et al. 2025; Ruan et al. 2023; Wu et al. 2023). Four genes on this list were not identified in previous studies exploring genomic fragility, underscoring the value of our new approach. These results suggest that replication stress during human brain development could alter tumor suppressor genes and thus contribute to the development of brain cancers.

**Table 1:** Tumor suppressor genes identified among the top 200 CFSs. The 18 tumor suppressor genes identified among the top 200 CFSs are listed together with their respective rankings. Genes ranked among the top 10 CFSs are highlighted in yellow. Newly identified fragile sites and genes previously implicated in brain cancers are indicated.

| Tumor suppressor gene | Ranking in our Top 200 CFSs | Newly identified fragile sites | Brain cancer |
|---|---|---|---|
| ADAM22 | 41 | X | X |
| CADM2 | 5 |  | X |
| CTNNA2 | 28 |  | X |
| CTNNA3 | 9 |  |  |
| DCC | 44 |  | X |
| EPHA7 | 131 | X | X |
| GABRB3 | 19 |  | X |
| GNAI1 | 22 |  |  |
| LRRC4C | 1 |  | X |
| LSAMP | 105 |  | X |
| NBEA | 149 |  |  |
| NEGR1 | 74 |  | X |
| NRXN1 | 2 |  | X |
| PRDM5 | 114 | X | X |
| PRKN | 21 |  | X |
| PTPRK | 167 |  |  |
| RBMS3 | 70 |  | X |
| TUSC3 | 190 | X | X |

### Organoids that undergo a replicative stress at an early-stage (D6) exhibit rearrangements at a later stage (D40)

To determine whether organoids exposed to replicative stress between days 6 and 7 exhibit genomic rearrangements (deletions, duplications, insertions and/or translocations) at later stages, we performed bulk high-depth whole-genome sequencing at ∼160x coverage on D40 organoids, with or without APH treatment between days 6 and 7. Two DNA samples originated from two independent differentiation batches (D40 #1 and D40 #2). Structural variant calling was performed using Manta, enabling the identification of variants enriched in APH-treated organoids compared to NT controls. Genomic rearrangements were detected in both D40 organoid batches and consisted predominantly of translocations. In D40 #1 organoids, we identified 21 translocations, 2 deletions, and 1 duplication (Fig. 6A). In D40 #2 organoids, we detected 30 translocations, 2 deletions, and 1 insertion (Fig. 6B).

**Figure 6.**
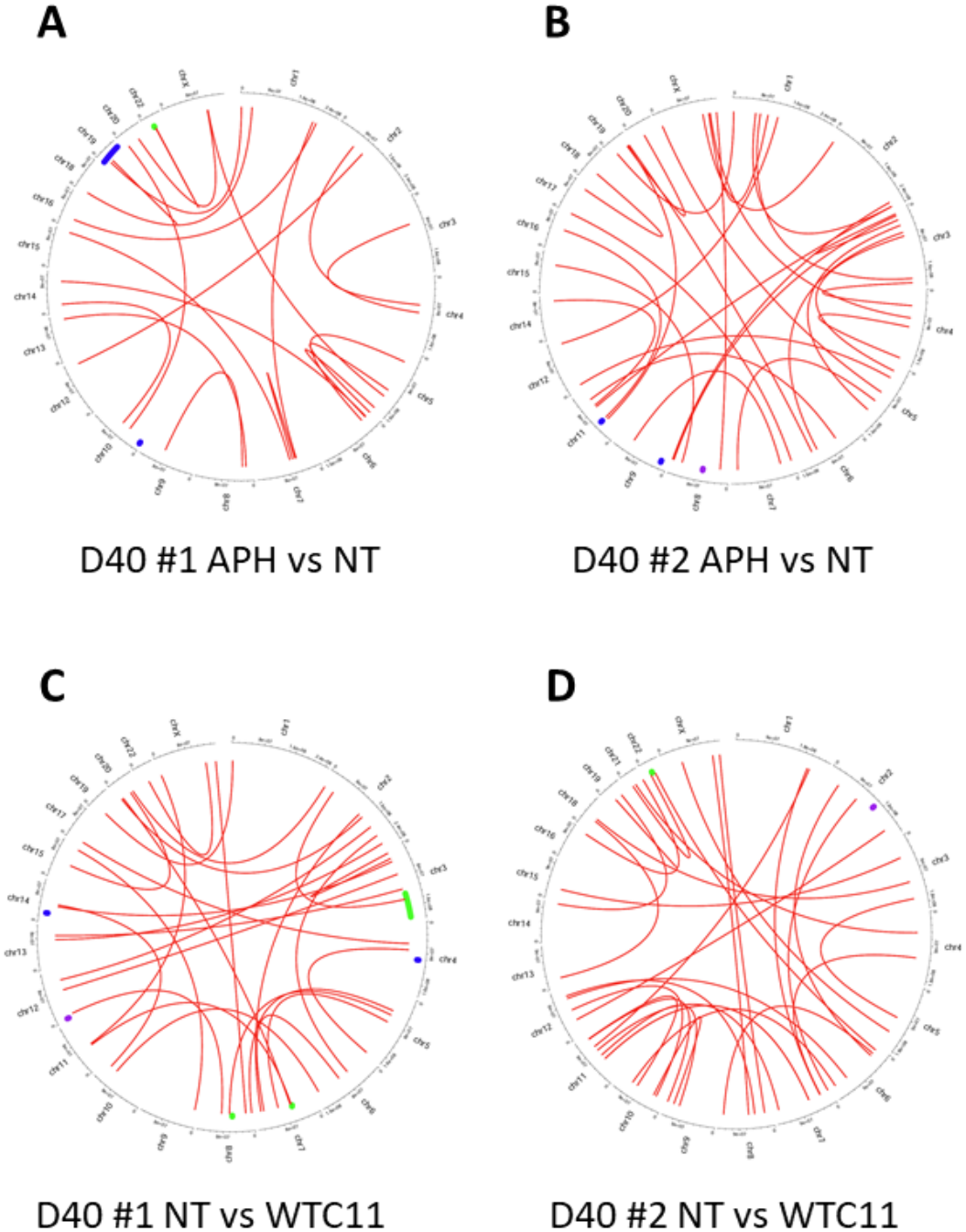
Organoids treated or not with APH exhibit genomic rearrangements. **(A, B)** Circos plots showing rearrangements detected in APH-treated organoids at day 40 in D40 #1 (A) and D40 #2 (B). **(C, D)** Circos plots showing rearrangements detected in NT organoids in D40 #1 (C) and D40 #2 (D). Red lines indicate translocations, blue bars indicate deletions, green bars indicate duplications, and purple bars indicate insertions.

These results suggest that replicative stress during neural progenitor cell (NPC) divisions induces genomic rearrangements that persist and remain detectable at D40. We next quantified the number of genes affected by structural variants. A total of 31 and 38 genes were rearranged in D40 #1 organoids and D40 #2 organoids, respectively. We then assessed whether these genes correspond to potential common fragile sites (CFSs). One CFS (LNC-LBCS) overlapped a translocation breakpoint in D40 #1 organoids. In D40 #2 organoids, three CFSs (DLG2, LRRC4C and LINC01414) were affected, with LRRC4C and DLG2 involved in translocations and LINC01414 in an insertion event (Table 2).

**Table 2.** Intersection between rearrangements identified in D40 organoids and CFSs. The type of rearrangement is indicated in the column “Structural variant at D40”. For translocations, the first coordinate corresponds to the position of the translocation in the gene, and the second coordinate to the region it is translocated with. CFSs are underlined in yellow, and their ranking is indicated. Intersections with recurrent DNA break clusters (RDCs) identified in mouse (Wei et al., 2016, Wei et al., 2018, Corazzi et al., 2024) or human (Wang et al., 2020) NPCs or extremities of rearrangements identified in human neurons from a healthy post-mortem brain (Sun et al., 2024) are indicated.

|  | **Structural variant at D40** | **CFSs** | **CFS Ranking** | **RDCs (Mouse)** | **RDCs (Human)** | **Breaks (neurons)** |
|---|---|---|---|---|---|---|
| D40 #1 APH vs NT | Translocation G[chr6:19611445[ - ]chr5:175201349]T | LNC-LBCS | 57 |  |  |  |
|  | Translocation GT]chr3:65537174] - TA]chr4:74413775] |  | 1440 | MAGI1 |  |  |
|  | Translocation AT[chr5:135817988[ - ]chrX:109977469]TA |  | 55814 |  |  | SLC25A48 |
| D40 #2 APH vs NT | Translocation [chr11:83566624[T - [chr2:236700991[T | DLG2 | 25 | DLG2 | DLG2 | DLG2 |
|  | Translocation [chr11:41225425[AT - [chr19:48332406[TT | LRRC4C | 1 | LRRC4C | LRRC4C | LRRC4C |
|  | Insertion chr8:64060857 | LINC01414 | 90 |  |  |  |
|  | Translocation A]chr1:57447956] - A]chr2:236439332] |  | 784 | DAB1 | DAB1 | DAB1 |
|  | Translocation ]chr5:36634380]T - T[chr12:9871127[ |  | 7233 | SLC1A3 |  |  |
|  | Translocation G]chr11:88892246] - A]chr14:94722766] |  | 381 |  |  | GRM5 |
|  | Translocation G]chr3:178651222] - A]chr1:69465239] |  | 1628 |  |  | KCNMB2 |
|  | Translocation [chr3:24169738[T - [chr3:7779450[C |  | 2225 |  |  | THRB |
|  | Translocation TA[chr3:189695065[ - ]chr4:41853705]AC |  | 487 |  |  | TP63 |
|  | Translocation ]chr4:73267273]G - C[chrX:137119762[ |  | 1021 |  |  | ANKRD17-DT |
|  | Translocation C[chr5:17236155[ - ]chr3:68152289]T |  | 9346 |  |  | BASP1 |
|  | Translocation A[chr12:125012807[ - ]chr1:114636394]G |  | 19347 |  |  | BRI3BP |
|  | Translocation ]chr2:12929457]A - A[chrX:118385192[ |  | 4004 |  |  | ENSG00000225649 |
|  | Translocation G]chr3:178651222] - A]chr1:69465239] |  | 2166 |  |  | ENSG00000275163 |
| D40 #1 NT vs WTC11 | Translocation CAA[chr5:59141111[ - ]chr8:64771146]AAT | PDE4D | 16 | PDE4D |  | PDE4D |
|  | Translocation G[chr8:4456887[ - ]chr5:46385675]C |  | 349 | CSMD1 | CSMD1 | CSMD1 |
|  | Translocation ]chr20:36672768]TC - GT[chr15:45346184[ |  | 22213 |  |  | NDRG3 |
|  | Translocation [chr2:137653177[T - [chr20:6570340[G |  | 277 |  |  | THSD7B |
|  | Translocation [chr3:24169730[T - [chr3:7779472[G |  | 2225 |  |  | THRB |
|  | Translocation ]chr8:64771146]AAT - CAA[chr5:59141111[ |  | 411 |  |  | CYP7B1 |
|  | Translocation ]chr6:65179333]G - A[chr2:202054356[ |  | 844 |  |  | EYS |
|  | Translocation ]chr3:113121350]C - A[chr13:87913646[ |  | 31049 |  |  | NEPRO-AS1 |
|  | Translocation ]chr3:70419014]T - T[chr12:80014779[ |  | 1762 |  |  | SAMMSON |
|  | Translocation ]chr4:73267273]G - C[chr5:181073525[ |  | 1021 |  |  | ANKRD17-DT |
|  | Insertion chr12:4723986-4723999 |  | 11334 |  |  | ENSG00000255639 |
| D40 #2 NT vs WTC11 | Translocation [chr6:122544262[A - [chr12:106435333[T | PKIB | 138 |  |  | PKIB |
|  | Translocation CA[chr10:82566930[ - ]chr11:124810993]AT | NRG3 | 10 | NRG3 | NRG3 | NRG3 |
|  | Translocation AA[chr7:28335419[ - ]chr4:123675644]AT |  | 1346 | CREB5 |  |  |
|  | Translocation ]chr4:123675644]AT - AA[chr7:28335419[ |  | 2486 |  |  | LINC01091 |
|  | Insertion chr2:146833331-146833334 |  | 2051 |  |  | LINC01911 |
|  | Translocation [chr6:12919290[G - [chr22:29587760[G |  | 1325 |  |  | PHACTR1 |
|  | Translocation [chr5:96310785[TA - [chr3:167994626[AT |  | 1968 |  |  | ENSG00000251314 |
|  | Translocation G]chr9:117997294] - C]chr10:31054351] |  | 439 |  |  | ENSG00000284977 |

We also compared the rearrangements obtained with the recurrent break sites previously observed in mouse (Wei, 2016; Wei, 2018; Corazzi, 2024) and human (Wang, 2020) NPCs following replicative stress, as well as with the breakpoints of rearrangements mapped by single-cell sequencing in human neurons from a healthy brain (Sun, 2024) (Table 2). Remarkably, two genes, DLG2 and LRRC4C, identified in D40 #2, classified as CFSs in our study, were previously identified as RDCs in mouse and human and broken in post-mortem neurons (Table 2), suggesting that these genes exhibit high fragility. This result is consistent with the top ranking of DLG2 and LRRC4C, 25 and 1, respectively.

### Genomic instability is also observed in untreated organoids

Given that endogenous replicative stress occurs during NPC divisions, we sought to determine whether genomic rearrangements could also arise in NT organoids during normal differentiation. To address this, we performed high-depth whole-genome sequencing at ∼160× coverage on WTC11 cells, the induced pluripotent stem cells (iPSCs) used for organoid differentiation. Structural variant calling was then conducted using Manta, comparing NT organoids to the WTC11 reference. Genomic rearrangements detected in D40 NT organoids were predominantly translocations. In D40 #1 NT organoids, we observed 28 translocations, 2 deletions, 1 insertion, and 3 duplications (Fig. 6C). In D40 #2 NT organoids, 31 translocations, 1 insertion, and 1 duplication were detected (Fig. 6D). A total of 40 genes were rearranged in D40 #1 and 39 in D40 #2 NT organoids. Among these, three genes mapped to potential common fragile sites (CFSs) (Table 2).

We further compared the identified rearrangements with previously reported RDCs in mouse (Wei et al. 2016, 2018; Corazzi et al. 2024) and human (M. Wang et al. 2020) NPCs under replicative stress, as well as with rearrangement breakpoints identified by single-cell sequencing in neurons from healthy human brains (Sun et al. 2024) (Table 2). Notably, among the three genes identified as CFSs in our dataset (NRG3, PDE4D, and PKIB), NRG3 and PDE4D have also been reported as RDCs in human or mouse NPCs and broken in post-mortem neurons (Table 2). This result is consistent with the top ranking of NRG3 and PDE4D, 10 and 16, respectively.

As a control, we also compared APH-treated organoids to WTC11 cells and obtained results almost similar to those observed when comparing APH-treated to NT organoids, further supporting the robustness and consistency of our analysis (Supplementary Fig. 6A & Supplementary Table 2). These findings indicate that genomic rearrangements occur in non-treated organoids, supporting the notion that replicative stress arises endogenously during neural progenitor expansion.

## DISCUSSION

In this study, we aimed to rank CFSs according to their likelihood of being fragile in NPCs, using properties described in previous studies, particularly those identified through genome-wide analyses in lymphoblasts (Brison et al. 2019). While CFSs have been extensively studied in various cell lines, such as lymphoblasts, fibroblasts, and erythrocytes, they have not been investigated in the context of developing tissues (Le Tallec et al. 2013). Here, we examined CFSs in cerebral organoids derived from WTC11 induced pluripotent stem cells during a stage of active NPC proliferation. We compared the NPC-specific CFSs identified in this study with those previously characterized in the lymphoblastoid JEFF cell line (Brison et al. 2019). Of the 76 long genes (>200 kb) significantly delayed upon APH treatment in lymphoblasts, only 21 overlapped with the CFSs identified in our study (Supplementary Table 1). This finding underscores the cell-type specificity of CFSs and highlights the importance of mapping these sites in models that recapitulate developmental processes to understand their potential contribution to human disease. Given the critical role of genome stability in human brain development (McKinnon 2013), identifying genes highly susceptible to instability is essential for understanding potential contributors to brain pathologies.

The primary objective of our machine learning approach was to establish a genome-wide ranking system based on continuous measures of CFS features, rather than identifying novel genomic features associated with CFSs. The high performance of the model (AUC = 0.956 ± 0.032) reflects the biological relevance of the selected features (sum_brdu, sum_repli, and FPKM) and their ability to generalize the CFS signature beyond the binary training set. Model robustness was confirmed by a permutation test (n = 1000 label shuffles, p < 0.001; Supplementary Fig. 4B). Notably, gene length, a key criterion used to define CFSs, was excluded from the final model because of its redundancy with the sum_brdu feature, which naturally scales with gene length. The model trained on organoids could identify known cytogenetic CFSs when applied to lymphoblast data without retraining, indicating that it could potentially be applied to other cell types for which replication timing, APH-induced under-replicated regions, and transcriptomic data are available.

The biological relevance of our ranking was further supported by the overlap between the 200 top-ranked genes and those enriched in DNA double-strand breaks (DSBs) previously identified in human and mouse neural progenitor cells and post-mortem neurons (Wei et al. 2016, 2018; Corazzi et al. 2024; M. Wang et al. 2020; Sun et al. 2024). The top-ranked genes were also enriched for genes associated with neurodevelopmental disorders in the DisGeNET and SFARI Gene databases. The list included 10 annotated long non-coding RNAs and 11 long transcripts without assigned gene names. Two long non-coding RNAs, LNC-LBCS and LINC01414, were altered in D40 cerebral organoids. LNC-LBCS has previously been described as a bladder tumor suppressor, whereas the function of LINC01414 remains unknown (Xu Chen et al. 2019). Other long non-coding RNAs in the list, including LINC01122, LINC00598, LINC01376, LINC01515, and LINC00882, have been reported to be involved in the proliferation of various cell types (Shang et al. 2025; Peng et al. 2023; D. Liu et al. 2021; Gao et al. 2025). Overall, our study identifies new CFSs that may contribute to abnormal brain development under conditions of excessive replicative stress during NPC proliferation, providing a resource for identifying genes potentially involved in neuropathologies or brain tumor progression.

One notable CFS we identified is PRKN (PARK2 or Parkin), which ranked 21st. This E3 ubiquitin ligase colocalizes with the fragile site FRA6E and has been implicated in Parkinson’s disease (Denison et al. 2003; von Coelln et al. 2004). PRKN also functions as a tumor suppressor and has been implicated in glioma and glioblastoma (Yeo et al. 2012; Veeriah et al. 2010). PRKN has additionally been described as a transcriptional repressor of p53 (da Costa et al. 2009). This gene is frequently rearranged, with a high incidence of loss (Veeriah et al. 2010). Given its biological functions and intrinsic genomic instability, PRKN is a strong candidate for a genuine CFS. Its disruption during brain development could potentially promote genomic rearrangements contributing to brain tumorigenesis or, more speculatively, to Parkinson’s disease.

Another notable finding concerns the thyroid hormone receptor beta gene (THRB), a > 300-kb gene that is actively transcribed and located within a replication-timing transition region in D7 organoids (Supplementary Fig. 6B). THRB was affected in two independent samples (D40 #2 APH-treated organoids, and D40 #1 NT organoids) and was also identified in the study by Sun *et al*. (Table 2). Consistent with its low ranking in our classification (rank 2225), THRB did not contain an under-replicated region under APH conditions (Supplementary Fig. 6B). The characteristics of this gene are reminiscent of recurrent DNA break clusters (RDCs) associated with timing-transition-region fragile sites (TTRFSs) previously described (Corazzi et al. 2024). Mutations in THRB cause resistance to thyroid hormone beta (RTHβ), characterized by elevated circulating levels of free thyroid hormones T3 and T4 (Pappa et Refetoff 2021). In mice, mutations that abolish T3 binding result in severe cerebellar abnormalities and learning defects (Hashimoto et al. 2001). Thyroid hormones play crucial roles in neuronal myelination and migration, and their deficiency during cortical development can disrupt normal cortical layer formation (Bernal 2007). Thus, genomic rearrangements affecting THRB potentially contribute to neurodevelopmental abnormalities. This finding also supports the value of identifying structural variants that emerge during the differentiation of cerebral organoids, both under physiological conditions and following transient exposure to aphidicolin at day 6.

Although our current structural-variant analysis is limited in scale, it provides a framework that could be expanded to systematically characterize genomic instability during cerebral organoid development. A more comprehensive quantitative and qualitative analysis of structural variants arising under both physiological conditions and increased replication stress would enable to identify genomic regions that are particularly susceptible to rearrangement during brain development. This approach would complement our predictive analyses aimed at identifying genes that fulfill established CFS criteria. It could also reveal additional classes of fragile genomic regions and, potentially, provide the basis for developing predictive models tailored to these regions. The combination of predictive modeling with direct identification of structural variants could achieve a more comprehensive and accurate characterization of fragile genomic regions that may contribute to human brain disorders.

Several limitations of this study should be acknowledged. First, cross-validation and permutation testing (Supplementary Fig. 4) indicated that model performance was not due to overfitting to the training set. Leave-One-Chromosome-Out cross-validation yielded a similar performance (pooled AUC = 0.965), indicating that the model’s performance was not simply inflated by spatial autocorrelation between neighboring genes. However, the model has not been evaluated against experimentally mapped breakpoint sites in the same biological model, cerebral organoids. The significant overlap between the top 200 CFSs and breakpoint datasets from mouse and human NPCs and human post-mortem neurons provides partial validation of the approach (Fig. 5C). Moreover, the overlap between several structural variants identified in D40 organoids and predicted CFSs (Fig. 6, Table 2) provides further evidence for the genomic fragility of several identified CFSs in the same model system. A related limitation concerns the training labels themselves. The positive and negative pCFS sets were defined computationally from the same Repli-seq, RNA-seq, and BrdU-seq datasets subsequently used to derive the model features, rather than from independent experimental evidence of fragility at these loci. Thus, the model is trained to reproduce a computationally derived CFS classification. Nevertheless, the model trained on organoids applied to lymphoblasts, without retraining, recovered at least one top-ranked gene in 27 of the 39 cytogenetically defined CFSs (significantly more than expected by chance; Supplementary Fig. 5A), which provides independent support for the validity of the approach.

## METHODS

### iPS culture and differentiation into cerebral organoids

Cerebral organoids were generated from the WTC11 iPSC line obtained from the Coriell Institute. iPSCs were cultured in mTeSR+ medium (STEMCELL Technologies, 100-0276) on plates pre-coated with Matrigel (Thermo Fisher Scientific, 11573560). The culture medium was changed every two days, and iPSCs were passaged when they reached approximately 70% confluence. One or two passages were performed before initiating differentiation. Cerebral organoid differentiation was performed using the STEMdiff™ Cerebral Organoid Kit (STEMCELL Technologies, 08570) according to the manufacturer’s instructions. Replication stress was induced between days 6 and 7 of differentiation by treatment with aphidicolin (Sigma-Aldrich, A0781) for 16 h. iPSCs and cerebral organoids were maintained at 37°C in a humidified atmosphere containing 5% CO₂.

### Organoid dissociation

Organoids were collected in tubes and washed twice with PBS. Five volumes of trypsin (Life Technologies, 25300-054) were added, and the organoids were incubated at 37°C for 8–9 min. One volume of FBS (Thermo Fisher Scientific, A5256701) was then added to neutralize trypsin. The cells were subsequently dissociated by pipetting.

### Bi-parametric analysis of the cell cycle by flow cytometry

Bi-parametric analysis was performed using the Click-iT® EdU Alexa Fluor® 647 Flow Cytometry Assay Kit (Thermo Fisher Scientific, C10424). Nascent DNA was labeled by adding EdU to the organoid culture medium at a final concentration of 50 µM. After 30 min, organoids were dissociated, and the cells were washed with 500 µL of 1% BSA and centrifuged at 200 × g for 5 min. The resulting pellet was resuspended in 100 µL of Click-iT® fixative and incubated for 15 min at room temperature in the dark. Cells were then washed with 1 mL of 1% BSA, and the pellet was resuspended in 100 µL of 1× Click-iT® saponin-based permeabilization and wash reagent and incubated for 15 min in the dark.

Next, 500 µL of Click-iT® reaction cocktail, consisting of 438 µL DPBS, 10 µL CuSO₄, 2.5 µL Alexa Fluor® 647, and 50 µL of 1× Click-iT® buffer additive, was added to the cell suspension. Samples were incubated for 30 min at room temperature in the dark. Cells were then washed twice, first with 850 µL of 1× Click-iT® saponin-based permeabilization and wash reagent and then with an additional 1 mL of the same reagent. The final pellet was resuspended in 500 µL of the permeabilization and wash reagent. FxCycle™ Violet Stain (Thermo Fisher Scientific, F10347) was added to a final concentration of 1 µg/mL. Samples were incubated for 30 min at room temperature in the dark before flow cytometry analysis.

### Nascent RNA-seq

Organoids were incubated with 0.5 mM 5-ethynyl uridine (EU) for 1 h at 37°C to label nascent RNA in untreated (NT) organoids. Organoids were then dissociated, and total RNA was extracted using the miRNeasy Kit for miRNA Purification (Qiagen, 217004) according to the manufacturer’s instructions. Total RNA quality was assessed using a Bioanalyzer with the Agilent RNA 6000 Nano Kit (Agilent, 5067-1511).

Nascent RNAs were isolated using the Click-iT™ Nascent RNA Capture Kit (Thermo Fisher Scientific, C10365) according to the manufacturer’s instructions. Following capture of biotinylated RNA on magnetic beads, RNA was eluted by resuspending the beads in 200 µL of 1× TE containing 0.1% SDS and 0.1 mg/mL proteinase K and incubating for 1 h at 56°C with shaking at 400 rpm. The eluate was recovered, and nascent RNA was extracted by phenol–chloroform extraction and ethanol precipitation. RNA was resuspended in 8 µL of RNase-free H₂O.

Directional RNA-seq libraries were prepared using the NEBNext® Ultra II Directional RNA Library Prep Kit for Illumina and NEBNext Multiplex Oligos for Illumina (NEB, E7710 or E7730), according to the manufacturer’s instructions. RNAs were fragmented for 15 min at 94°C to generate fragments of approximately 200 bp. Twelve amplification cycles were performed. Library quality was assessed using the Agilent High Sensitivity DNA Analysis Kit on a Bioanalyzer (Agilent, 5067-4626).

Libraries were sequenced on a NextSeq 500 platform using paired-end 2 × 75-bp sequencing, generating approximately 44 million reads per sample. Following sequencing, read quality was assessed using FastQC (v0.11.9). Reads were aligned to the human reference genome (hg38) using STAR (v2.7.10b) and the GRCh38.110.gtf annotation file. BAM files were converted, sorted, and indexed using SAMtools (v1.15.1) with the -f 0x2 -b options. Transcript abundance was quantified using StringTie (v2.2.1) with the --rf -e -B -G options. An output GTF file containing all genes and their corresponding FPKM values was generated for day 7 organoids. Genes with an FPKM value >0 were considered transcribed.

### Repli-seq

Organoids were incubated with 50 µM BrdU (Sigma-Aldrich, B9285) for 1 h at 37°C and subsequently dissociated. Cells were fixed and incubated at −20°C for at least 24 h. For cell sorting, fixed cells were washed with 1× PBS containing 0.1% Igepal and resuspended at a concentration of 2.5 × 10⁶ cells/mL. RNase (0.5 mg/mL; Roche, 10109169001) and propidium iodide (50 µg/mL; Sigma-Aldrich, P4170) were added, and the suspension was incubated for 30 min at room temperature. Singlet cells were sorted using a FACSAria Fusion flow cytometer (BD Biosciences) into four fractions corresponding to progressively later stages of S phase: S1, S2, S3, and S4. Sorted cells were collected in lysis buffer containing 50 mM Tris-HCl (pH 8.0), 10 mM EDTA (pH 8.0), 300 mM NaCl, 0.5% SDS, 0.2 mg/mL freshly added proteinase K, and 0.5 mg/mL freshly added RNase A. Samples were incubated at 65°C for 2 h and stored at −20°C in the dark.

Genomic DNA was isolated from each sample by phenol–chloroform extraction followed by ethanol precipitation. DNA was sonicated four times for 30 s, with 30-s intervals between pulses, using the high-power setting of a Bioruptor water-bath sonicator (Diagenode) at 4°C, generating fragments of approximately 500–1,000 bp.

For each sample, 300 ng of sonicated DNA was denatured by incubation at 95°C for 5 min. Monoclonal anti-BrdU antibody (BD Biosciences, 347580) was added to a final concentration of 5.56 µg/mL in 2× IP buffer containing 20 mM Tris-HCl (pH 8.0), 2 mM EDTA (pH 8.0), 300 mM NaCl, 1% Triton X-100, and 14 mM NaOH. BrdU-labeled DNA was immunoprecipitated using 50 µL of protein G-coated magnetic beads (Thermo Fisher Scientific, 10004D) per sample. Beads, antibody, and BrdU-labeled DNA were incubated for 3 h at 4°C on a rotating wheel.

The beads were washed once with IP buffer containing 10 mM Tris-HCl (pH 8.0), 1 mM EDTA (pH 8.0), 150 mM NaCl, 0.5% Triton X-100, and 7 mM NaOH; twice with buffer B containing 20 mM Tris-HCl (pH 8.0), 2 mM EDTA (pH 8.0), 250 mM NaCl, and 0.25% Triton X-100; and twice with TE buffer (pH 8.0). DNA was eluted by incubating the beads at 37°C for 2 h in 270 µL of TE buffer (pH 8.0) containing 1% SDS and 0.5 mg/mL proteinase K. DNA was purified by phenol–chloroform extraction and ethanol precipitation and resuspended in 17 µL of H₂O.

The immunoprecipitated DNA was subsequently fragmented using an M220 Focused-ultrasonicator (Covaris) with microTUBE-15 AFA bead screw-cap tubes (Covaris, PN520145) to obtain fragments of approximately 250 bp. The sonication parameters were as follows: peak incident power, 30 W; duty factor, 20%; cycles per burst, 50; treatment time, 80 s; and temperature, 20°C.

One nanogram of DNA was amplified using the SeqPlex™ Enhanced DNA Amplification Kit (Sigma-Aldrich, SEQXE) according to the manufacturer’s instructions. Twenty-two amplification cycles were performed. Sequencing libraries were subsequently prepared using the NEBNext® Ultra™ II DNA Library Prep Kit for Illumina and NEBNext Multiplex Oligos for Illumina (NEB, E7145 and E7710 or E7730), according to the manufacturer’s instructions. Library preparation was performed using 200 ng of amplified DNA with three amplification cycles. DNA was eluted in 20 µL of 0.1× TE buffer.

Library quality was assessed using the Agilent High Sensitivity DNA Analysis Kit on a Bioanalyzer (Agilent, 5067-4626). Libraries were sequenced on a NextSeq 500 platform using paired-end 2 × 75-bp sequencing, generating approximately 45 million reads per sample. Following sequencing, read quality was assessed using FastQC (v0.11.9). Reads were aligned to the human reference genome (hg38) using Bowtie2 (v2.5.1) with default parameters. BAM files were converted, sorted, and indexed using SAMtools (v1.18) with the -f 0x2 -b options.

BAM files were subsequently processed in Galaxy. Coverage files in BedGraph format were generated using bamCoverage (Galaxy version 3.5.4+galaxy0), with a bin size of 10,000 bp and a smoothing length of 50,000 bp. To normalize coverage between the S1, S2, S3, and S4 fractions, the total number of reads aligned to the mitochondrial genome was calculated for each S-phase fraction. Each genomic coverage value obtained from bamCoverage was then divided by the corresponding mitochondrial read count for that fraction.

To analyze replication timing in regions flanking genes, custom Python scripts were used to calculate replication timing within 100-kb windows upstream and downstream of the transcription start site (TSS), transcription termination site (TTS), and midpoint of each gene. The proportion of nascent DNA associated with each S-phase fraction (S1–S4) was calculated for the corresponding genomic regions.

### Identification of under-replicated regions and related bioinformatics analysis

Organoids were incubated with 50 µM BrdU (Sigma, B9285) for 1 hour for NT organoids or for 3 hours after treatment for APH-treated organoids at 37°C. Organoids were dissociated and DNA extracted with DNeasy Blood and Tissue Kit (Qiagen, 69506) according to the manufacturer’s instructions. Elution was done in 100 µL TE 1X. Genomic DNA was sonicated four times for 30 s each, at 30 s intervals, in the high mode at 4°C in a Bioruptor water bath sonicator (Diagenode), to obtain fragments from 500 to 1 000 bp in size. 300 ng of sonicated DNA was denatured by incubation at 95°C for 5 min. We added monoclonal anti-BrdU antibody (BD Biosciences, 347580) at a final concentration of 5.56 µg/mL in IP 2X buffer (20 mM Tris pH 8.0; 2 mM EDTA pH 8.0; 300 mM NaCl; 1% Triton X-100, and 14 mM NaOH) overnight at 4°C, followed by addition of Dynabeads protein G (ThermoFisher Scientific, 10004D). We used 50 µL of protein-G-coated magnetic beads (Thermo Fisher Scientific, 10004D) per sample to pull down the anti-BrdU antibody. Beads and BrdU-labeled DNA were incubated for 3 hours at 4°C on a rotating wheel. The beads were then washed once with IP 1X buffer (10 mM Tris pH 8.0; 1 mM EDTA pH 8.0; 150 mM NaCl; 0.5% Triton X-100, and 7 mM NaOH), twice with buffer B (20 mM Tris pH 8.0, 2 mM EDTA pH 8.0, 250 mM NaCl, 0.25% Triton X-100) and then twice with TE 1X buffer pH 8.0. The DNA was eluted by incubating the beads at 37°C for 2 hours in 270 µL TE 1X buffer pH 8.0, to which we added 1% SDS and 0.5 mg/ml proteinase K. DNA was purified by phenol–chloroform extraction and alcohol precipitation and resuspended in 17 µL H_2_O. Precipitated DNA was then sonicated with M220 Focused-ultrasonicator (Covaris) in microTUBE-15 AFA bead screw cap (Covaris, PN520145) to obtain 250 bp fragments, with the following parameters: peak incident power 30 W; duty factor 20%; cycles per burst 50; treatment time 80s; T°C 20°C. 1 ng of DNA was amplified with SeqPlex^™^ Enhanced DNA Amplification kit (Sigma-Aldrich, SEQXE) according to the manufacturer’s instructions. 21 amplification cycles were performed. Libraries were then constructed with the NEBNext® Ultra™ II DNA Library Prep Kit for Illumina (NEB, E7145) and NEBNext Multiplex Oligos for Illumina (NEB, E7710 or E7730) according to the manufacturer’s instructions on 200 ng DNA with 3 amplification cycles. DNA was eluted in 20 µL TE 0.1X. Libraries were checked with Bioanalyzer High Sensitivity DNA Analysis (Agilent, 5067-4626). Libraries were sequenced on NextSeq 500 in paired-end 2×75 bp with 50.10^6^ reads per sample. After sequencing, library quality was checked with fastqc (v0.11.9). Alignment was done with Bowtie2 (v2.5.1), option--local, on the hg38 genome. Conversion, options -f 0x2 -b, sorting, and indexing were performed with samtools (v1.15.1). BAM files were then transferred to Galaxy. A bamCompare (Galaxy version 3.5.4+galaxy0) with APH condition as the first file and NT condition as the second file was realized, using the following parameters: Bin size in bases: 10 000, Smooth values using the following length in bases: 50 000, Method used for scaling the largest sample to the smallest: read count, how to compare the two files: compute the log_2_ of the number of reads ratio, Coverage file format: Bedgraph.

### Identification of the optimal concentration of aphidicolin treatment

The optimal aphidicolin concentration required to induce delayed replication in cerebral organoids has not previously been established. Accordingly, we evaluated a range of aphidicolin concentrations from 0.1 µM to 0.5 µM. For each concentration, the mean absolute difference (%) relative to the untreated condition (NT) was computed to quantify the global replication delay, defined as the genome-wide divergence between the NT condition and aphidicolin-treated samples.

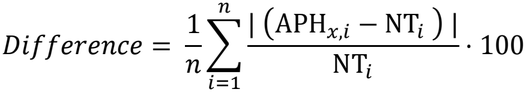

APH_x,i_ represents the value of the i^th^ 10 kb bin for the concentration x (from 0.1 μM to 0.5 μM).

NT_i_ corresponds to the value of the i^th^ 10 kb bin for the untreated condition. The bin is excluded if NTi = 0.

n is the total number of 10 kb bins across the genome.

### Local Position of Under-replicated Regions around genes

To characterize the distribution of URRs along initial pCFS gene bodies, each gene was divided into 20 equal-length bins from start to end coordinates from the genome annotation file. For each URR overlapping a given gene, the proportion of each bin covered by the URR was computed, and the mean coverage profile was calculated across all genes. A Monte Carlo simulation was performed over 1,000 iterations to generate a random distribution, in which each URR was randomly relocated around its gene body, retaining at least one bin of overlap with the gene.

### pCFS list generation

Known genes of the human genome were extracted from the Ensembl annotation file *Homo_sapiens.GRCh38.110.gtf*.

Genes were included in the initial set of pCFSs only if they met the following four criteria:

1. **Gene length** > 200 kb: the length of each gene was computed as the difference between the end and the start coordinates from the Ensembl annotation file.
2. **Gene expression**: FPKM > 0, using values previously computed with StringTie to capture all transcribed genes.
3. **Late replication timing**: The gene replication timing must predominantly occur in the S3 or S4 phases, the two latest phases of the four-fraction Repli-seq experiment. For each gene, the relative distribution of each replication phase across the gene body was computed using the following formula

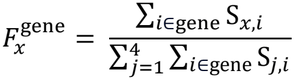

Where S_x,i_ represents the Repli-seq signal of the i^th^ bin for phase x. ∑ *i*∈gene denotes all bins within the gene body. The denominator represents the total Repli-seq signal across all four phases for the considered gene. *F_x_*^gene^ corresponds to the relative fraction of the phase x for the gene. A gene is classified as late-replicating and selected if its signal is predominantly in the later stages: (*F_3_*^gene^ > *F_1_*^gene^ **and** *F_3_*^gene^ > *F_2_*^gene^) **or** (*F_4_*^gene^ > *F_1_*^gene^ **and** *F_4_*^gene^ > *F_2_*^gene^)
4. **Under-replicated region**: The gene must overlap an under-replicated region detected from BrdU-seq data. This experiment provides genome-wide profiles of newly synthesized DNA intensity of the untreated and the treated cerebral organoids with 0.4 μM APH. A bigwig file corresponding to the log_2_(0.4 μM APH / NT) ratio was generated with deepTools bamCompare from the BAM files (1 bin = 10 kb). This profile revealed large genomic domains exhibiting strong under-replication. To highlight the most under-replicated regions, we applied a Gaussian Hidden Markov Model (GHMM) to the log2(0.4 μM APH / NT) profile, using the Python package hmmlearn (v0.3.3). The GHMM was trained on the whole genome. The state with the lowest mean was taken as the under-replicated state, and domains of reduced log2(0.4 μM APH / NT) signal were called as under-replicated regions, according to the following parameters:

- 3 different states
- A minimum length of 50 kb (at least five consecutive bins of 10 kb)
- A probability of at least 99% that the bin belongs to the under-replicated state
- At least 1.5 standard deviations under the mean of the under-replicated state in the Gaussian function.
- Under-replicated regions separated by ≤ 10 kb were merged.
- Regions overlapping the ENCODE hg38 Blacklist (Amemiya et al., 2019; https://github.com/Boyle-Lab/Blacklist) were removed.

These criteria ensured the selection of highly confident under-replicated domains associated with replicative stress.

### Machine Learning-based approach to rank genes

To generate a ranked resource of potential common fragile sites (pCFSs) in cerebral organoids, a Random Forest classifier was implemented using the Python package scikit-learn (v1.7.2). The model was used to rank the genes according to their probability of being a CFS, using datasets closely related to the already known criteria identified in CFS. The model was trained on a positive class consisting of the 84 genes classified as initial pCFSs and a negative class comprising 91 genes that failed at least one of the four pCFS-defining criteria. To ensure heterogeneity and minimize bias toward a specific exclusion criterion, negative genes were drawn from every combination of unmet criteria, with at most seven genes each(2^4^ – 1 = 15 combinations).

A broad set of features was engineered to capture the replication landscape of each gene. To integrate the multi-fraction Repli-seq data into a single informative feature, profiles were processed into a global replication timing signal using the following formula:nucleotide archive

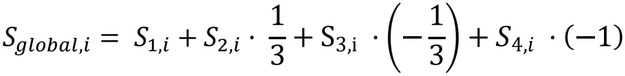

Where S_global,i_ represents the processed replication timing signal for the bin i. S_x,i_ corresponds to the fraction of the Repli-seq signal of the i^th^ bin for phase x.

S_global_ is a weighted sum of the four fractions. It ranges from +1 (early) to −1 (late), with values near 0 for mid-S phase.

For both the engineered Repli-seq profile and the under-replicated bamCompare log_2_(0.4 μM APH / untreated) profile, seven metrics were computed across all bins overlapping each gene. These include the mean (mean_repli, mean_brdu), variance (var_repli, var_brdu), standard deviation (std_repli, std_brdu), sum (sum_repli, sum_brdu), maximum value across the gene body (max_repli, max_brdu), minimum value across the gene body (min_repli, min_brdu) and weighted mean (weighted_mean_repli, weighted_mean_brdu), weighted by the fraction of each bin overlapped by the gene, which reduces the influence of gene extremities, in addition to gene length and FPKM. These features were then used to train the first machine learning model.

A first Random Forest model composed of 1,000 decision trees and default scikit-learn parameters highlighted three key features among these, using the mean decrease of impurity and a parsimonious filtering (no more than one feature per dataset):

1. sum_repli, the sum of the engineered Repli-seq profile across the gene.
2. sum_brdu, the sum of BrdU signal across the gene.
3. FPKM.

A second Random Forest model was then trained using only these three features. Its performance was evaluated using a stratified five-fold cross-validation, in which the feature-selection step was repeated within each training fold to avoid information leakage. The classifier demonstrated high precision (0.914 ± 0.042 and 0.928 ± 0.046) and recall (0.933 ± 0.042 and 0.905 ± 0.047) for non-pCFS and pCFS classes, respectively. The classifier reached a mean area under the ROC curve (AUC) of 0.956 ± 0.032 across folds. This optimized model was then applied to all annotated human genes to compute their probability of being a pCFS (fraction of trees voting for the pCFS class).

To assess whether model performance could arise by chance, a permutation test was performed (1,000 permutations). Randomly shuffling class labels yielded a median AUC of 0.497, while the observed AUC of 0.956 was not reached by any permutation (p < 0.001), indicating that classification performance is above chance level (Supplementary Fig. 4B).

To assess whether model performance was biased by spatial autocorrelation between proximal genes, we performed a Leave-One-Chromosome-Out (LOCO) cross-validation; the model was trained on all chromosomes except one and evaluated on the excluded chromosome with feature selection repeated within each training set. Chromosomes with fewer than 2 positive examples or with no negative examples (chr4, chr9, chr11, chr14, chr15, chr17, chr19, chr20, chr21, chr22) were excluded from per-chromosome statistics, as AUC estimates become degenerate with such small sample sizes. The median per-chromosome AUC was 0.99 (range 0.77-1.00; n = 14 chromosomes), and the AUC computed across all 175 held-out predictions was 0.965. These results indicate that performance is maintained on chromosomes unseen during training and suggest that performance is not solely driven by spatial autocorrelation between neighboring genes.

### SFARI gene enrichment analysis

Autism-associated genes were retrieved from the SFARI Gene database. Only genes with a SFARI score of 1 (high confidence) or 2 (strong candidate) were retained (n = 1047). Genes were matched to our annotation by Ensembl identifier. The background was composed of genes > 200 kb and FPKM > 0 (N = 1626 genes, of which K = 265 are SFARI genes). Of the 200 top-ranked genes, 198 fell within the background, and 58 of them were SFARI genes (32.3 expected by chance, one-sided hypergeometric test, p = 6.2 x 10^−7^). As top-ranked genes were longer than background genes (median of 480 kb and 304 kb, respectively), we additionally compared the observed count with a null distribution generated from 10,000 random sets of 198 background genes matched for gene length (each gene being replaced by one of its nearest 30 neighbours in length, without replacement). Length-matched sets contained 40.1 ± 4.4 SFARI genes on average (empirical p = 2.0 x 10^−4^).

### Comparison with cytogenetic common fragile sites

To test whether the model recovers known common fragile sites, the Random Forest model trained on cerebral organoids was applied, without retraining, to human lymphoblasts, using the RNA-seq, Repli-seq and BrdU-seq data from Brison et al., 2019, and the same genome assembly (GENCODE v7). The Repli-seq was of 6 phases; therefore, the formula had to be slightly modified to ensure that the weight between phases was still equidistant when computing the merged Repli-seq profile. We then counted how many of the 39 cytogenetic fragile sites with a break frequency ≥ 1% contained at least one of the 200 top-ranked genes. To assess significance, we performed a Monte Carlo permutation test (10,000 draws), sampling random gene sets of the same size, matched for gene length and drawn among transcribed genes (FPKM > 0). The same test was applied to the top 300 genes.

### Workflow reproducibility

All analyses were implemented using Snakemake to ensure reproducibility of the bioinformatic pipeline, from raw FASTQ files to final outputs. The workflow is organized into modular steps encompassing data preprocessing, signal quantification, dataset generation, machine learning model training, and gene ranking. Configuration files and execution scripts are provided, along with the trained Random Forest model and the resulting gene prediction scores.

Parts of the analysis code were written and debugged with the assistance of a large language model (Claude, Anthropic). All code was reviewed, tested and run by the authors.

### Comparison with double-strand breakpoints identified in other studies

To assess the overlap between the top 200 pCFS-associated genes and recurrent DNA break regions identified following aphidicolin (APH) treatment in mouse NPCs (Wei et al., 2016; Wei et al., 2018; Corazzi et al., 2024) and in human NPCs (Wang et al., 2020), overlaps were considered valid only when gene names were identical. In contrast, for comparisons with breakpoints identified in neurons isolated from post-mortem healthy adult human brains (Sun et al., 2024), overlaps were validated when annotated breakpoint coordinates fell within the identified pCFS.

### pCFSs enrichment analysis

We performed an enrichment analysis of the top 200 CFSs using the Enrichment Analysis Visualization Appyter (Clarke et al., 2021) available on https://appyters.maayanlab.cloud/#/. We performed the enrichment with the DisGeNET database. We used pCFSs as the dataset and all transcribed genes in day 7 organoids as background. The same analysis was applied to the control gene sets: long, late-replicating, transcribed genes outside the top 200, and length-matched random genes.

### Measuring organoid size during development

A macro has been created in Fiji to measure the µm² area of the organoids using the Set Measurements command. The images were calibrated and measured differently depending on the magnification at which they were taken. At maximum magnification, 250 µm = 624.3877 pixels; at intermediate magnification, 250 µm = 436.1387 pixels; at minimum magnification, 250 µm = 266.1522 pixels. The images were then combined and converted to 8 bits. A manual threshold was then applied to isolate structures of interest. Objects were analysed using the “Analyze Particles” function with a minimum threshold set at 50,000 µm².

### Immunofluorescence on cryosections

Organoids were collected and washed with PBS. They were incubated 30 min (for organoids before day 24) to 1 h (for organoids after day 24) in 4% paraformaldehyde at RT. They were then washed 3 times for 5 min with PBS and incubated in 30% sucrose for ∼4 h. Then they were transferred to OCT and frozen at −80°C. Slices of 14 µm were obtained in the cryostat. For labelling, slides were washed 3 times with PBS, incubated 5 min in PBS 0,1% Triton at RT, then incubated 1 h in PBS 0,1% Triton, 2% BSA at RT. Primary antibodies diluted in PBS 0,1% Triton, 2% BSA were then added, and slides were incubated at 4°C in a humid chamber overnight. Primary antibodies anti-SOX2 (R&D Systems, AF2018), anti-PH3 (Merck, 06-570), anti-HuC/D (ThermoFisher, 16A11), anti-CTIP2 (Abcam, ab18465), and anti-SATB2 (Abcam, ab51502) were used. Slides were then washed 3 times for 5 min with PBS and incubated with secondary antibodies diluted in PBS 0,1% Triton, 2% BSA, DAPI 1µg/mL 1 h at RT in the dark in a humid chamber. Secondary antibodies anti-goat DyLight 488 (Thermoscientific, SA5-10086), anti-mouse DyLight 650 (SA5-10169), anti-rabbit DyLight 550 (SA5-10039), anti-mouse DyLight 488 (SA5-10166) and anti-rat DyLight 550 (SA5-10027) were used. Slides were then washed 3 times 5 min with PBS 0,1% Triton and mounted with fluoromount (Life Technologies, 00-4958-02).

### Image acquisition

Organoids at day 7 and day 10 were imaged using Airyscan with a 25× silicone objective. Acquisitions were performed in Fast SR4Y mode.

Organoids older than 20 days were imaged using Airyscan acquisition mode due to their increased size and high nuclear density. At this stage, organoids contain a large number of closely packed nuclei, making accurate nuclear segmentation challenging with conventional confocal resolution.

To improve spatial resolution without substantially increasing acquisition time or image data size, imaging was performed using a 20× dry objective, which provides a large field of view suitable for whole-organoid acquisition. Because the resolution obtained in standard confocal mode with this objective was insufficient for reliable nuclei segmentation, the Super-Resolution (SR) mode of the Airyscan detector was used. This approach enabled enhanced resolution while maintaining reasonable acquisition time and manageable image file size.

The Airyscan 2 module replaces the conventional pinhole with a 32-element detector array arranged in a “flower” pattern, with each element capturing a portion of the emitted fluorescence Point Spread Function (PSF). This configuration improves spatial resolution to the nm in the XY plane.

Acquisitions were performed in Fast SR4Y mode, a rapid scanning mode that uses 4 pixels scanned simultaneously, with a pixel size corresponding to 2× the Nyquist criterion, ensuring high image quality. Acquisition parameters were as follows:

The objective used was an LD LCI Plan Apochromat 20X/0.8 DRY M27 (Pixel size (XY): 0.104 μm; Frame time: 2.5s; Pixel dwell time: 0.51 us). Bidirectional scanning and a piezo Z-stage were used to optimize acquisition speed and precision. Dichroic filters used were: MBS 488/561/639 for visible fluorophores and MBS 405 for DAPI. Laser powers were set as follows: Far Red: 10 %; Red: 15 %; 488: 10 %; DAPI: 3 %. The GaAsP-PMT detector gain was between 700 and 750 for all the channels. Spectral detection windows were configured as follows: Far Red: 643–735 nm; Red: 499–549 nm and 573–608 nm; 488: 500–548 nm; and DAPI: 350–460 nm. Laser power 100%; 405= 5.95mw / 488 = 5.87mW / 561 = 5.99 mW / 633 = 4.62mW.

### Image analysis and quantifications

Automatic nuclei detection was performed using QuPath (v0.5.1) with a workflow that integrates a pre-trained StarDist model (Schmidt et al. 2018; Bankhead et al. 2017; ADIBA 2026a). Segmentation outputs were exported as GeoJSON files for fluorescence analysis, and overlay images were visually assessed for segmentation quality. Fluorescence signals were analyzed with a custom analysis pipeline (ADIBA 2026b). Segmentation artifacts were first removed by applying size and intensity thresholds. For each nucleus, intensity statistics—such as mean and maximum pixel intensity—were computed for all fluorescence channels. Positive nuclei were determined using image-specific dynamic thresholds for each channel:

Thresholdmax = mean(max_intensity) + factormax * std(max_intensity)

Thresholdmean = mean(mean_intensity) + factormax * std(mean_intensity)

Where mean and std represent the average and standard deviation of the respective nuclear intensity measurements. The scaling factors were defined for each fluorescent channel. Pyknotic nuclei exhibiting chromatin condensation were identified based on high DAPI signal intensity, reduced nuclear area, and increased circularity.

### Statistical analysis

For each experimental condition (Untreated: NT and treated with aphidicolin: APH), a total of four independent organoids with three sections (slices) were analysed. Comparison between NT and APH conditions was performed using a non-parametric two-tailed Mann-Whitney U test. Principal component analysis (PCA) was performed on neuronal differentiation markers (SOX2, HUC/D+ and PH3) and pyknotic nuclei to assess maturation trajectories. Data were normalized using parameters computed and fitted on NT samples to define a reference maturation space. Treated samples (APH) were then projected into this space using the same transformation.

### Bulk sequencing and analysis to study rearrangements

Organoids or WTC11 were dissociated, and DNA was extracted with DNeasy Blood and Tissue Kit (Qiagen, 69506) according to the manufacturer’s instructions. 1 µg of DNA was then sonicated with an M220 Focused-ultrasonicator (Covaris) in microTUBE-15 AFA beads screw cap (Covaris, PN520145) to obtain 250 bp fragments, with the following parameters: peak incident power 30 W; duty factor 20%; cycles per burst 50; treatment time 80s; T°C 20°C. Libraries were then constructed with NEBNext® Ultra™ II DNA Library Prep Kit for Illumina (NEB, E7145) and NEBNext Multiplex Oligos for Illumina (NEB, E7395) according to the manufacturer’s instructions on 1 µg of sonicated DNA with 4 amplification cycles. Libraries were checked with Bioanalyzer High Sensitivity DNA Analysis (Agilent, 5067-4626). Libraries were sequenced on NovaSeq X Plus in paired-end 2×150 bp with 500 Go reads per sample. Structural variants were studied using the tool Manta.

## ACKNOWLEDGEMENTS

The authors thank the members of the laboratory of M-N.P. and V. Ribes for useful insights and discussions. We thank P. Gilardi-Hebenstreit and K. Marheineke for critical reading of the manuscript. We thank the ImagoSeine core facility of the Jacques Monod Institute platform, a member of the France BioImaging infrastructure (https://ror.org/01y7vt929) supported by the French National Research Agency (ANR-24-INBS-0005 FBI BIOGEN) and GIS-IBiSA, and the support of La Ligue contre le Cancer (R03/75-79), notably Nicolas Valentin for performing cell sorting. Sequencing of replication timing, BrdU-seq, and Nascent RNA-seq data was performed by the GENOM’IC core facility at Cochin-Paris Institute, and genomic DNA for structural variant analyses by Novogene.

## FUNDING

This project was supported by grants from La Ligue contre le cancer, comité d’Île-de-France (2020-2022), Association pour la Recherche sur le Cancer, projet ARC (ARCPJA2022060005125) and the Agence Nationale pour la Recherche (ANR-23-CE12-0003-01) obtained by M-N.P. A.M and T.B were recipient of a PhD fellowship from Université Paris Cité and. A.M benefit of a 6-months extension from the InldEx Formula. M-N.P is supported by Inserm.

## AUTHOR CONTRIBUTIONS

A.M: Conceptualization, Formal analysis, Methodology, Investigation, Validation. Writing-review & editing. T.B: Conceptualization, Formal analysis, Methodology, Investigation, Validation. Writing-review & editing. S.K: Methodology, Investigation, Supervision. S.A: Formal analysis, Methodology, Investigation, Validation. T.R: Formal analysis, Methodology, Investigation, Validation. K.B: Methodology, Supervision. M.B: Methodology, Supervision. M.D: Conceptualization, Writing-review & editing. G.M-R: Conceptualization, Methodology, Investigation, Validation, Funding acquisition, Writing-review & editing. M-N.P: Conceptualization, Funding acquisition, Project administration, Supervision, Validation, Visualization, Writing-original draft.

## SUPPLEMENTARY FIGURES AND TABLES

**Supplementary Figure 1.**
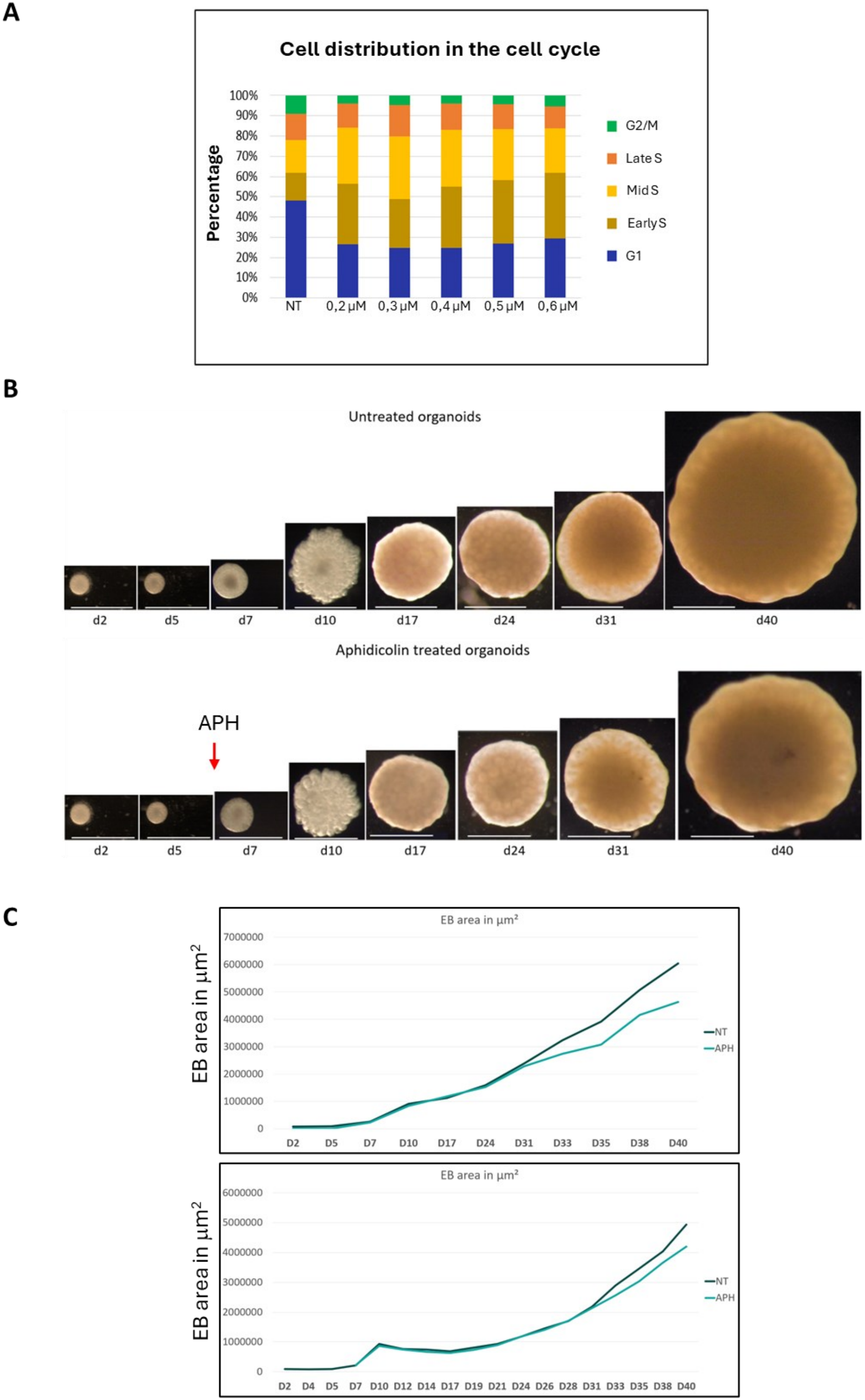
Cerebral organoids develop normally following a 16-hour replicative stress induced between days 6 and 7 (A) Distribution in the cell cycle of cells from untreated and APH treated day 7 organoids. Distribution of cells in the cell cycle according to the flow cytometry experiment shown in Fig. 1B. Green: cells in G2/M, blue: cells in G1, brown: cells in early S, yellow: cells in middle S, orange: cells in late S. **(B)** Representative images of cerebral organoids during development. Organoids were photographed under a stereomicroscope from day 2 (D2) to day 40 (D40) after embryoid body formation, either in the absence (top) or presence (bottom) of a 16-hour APH treatment applied between D6 and D7. Scale bar: 1 mm. **(C)** Monitoring of organoid size during development (N = 8-13). The area (µm²) of organoids treated or not treated with APH was measured in two independent experiments from D2 to D40. Dark blue curve: NT; light blue curve: APH.

**Supplementary Figure 2.**
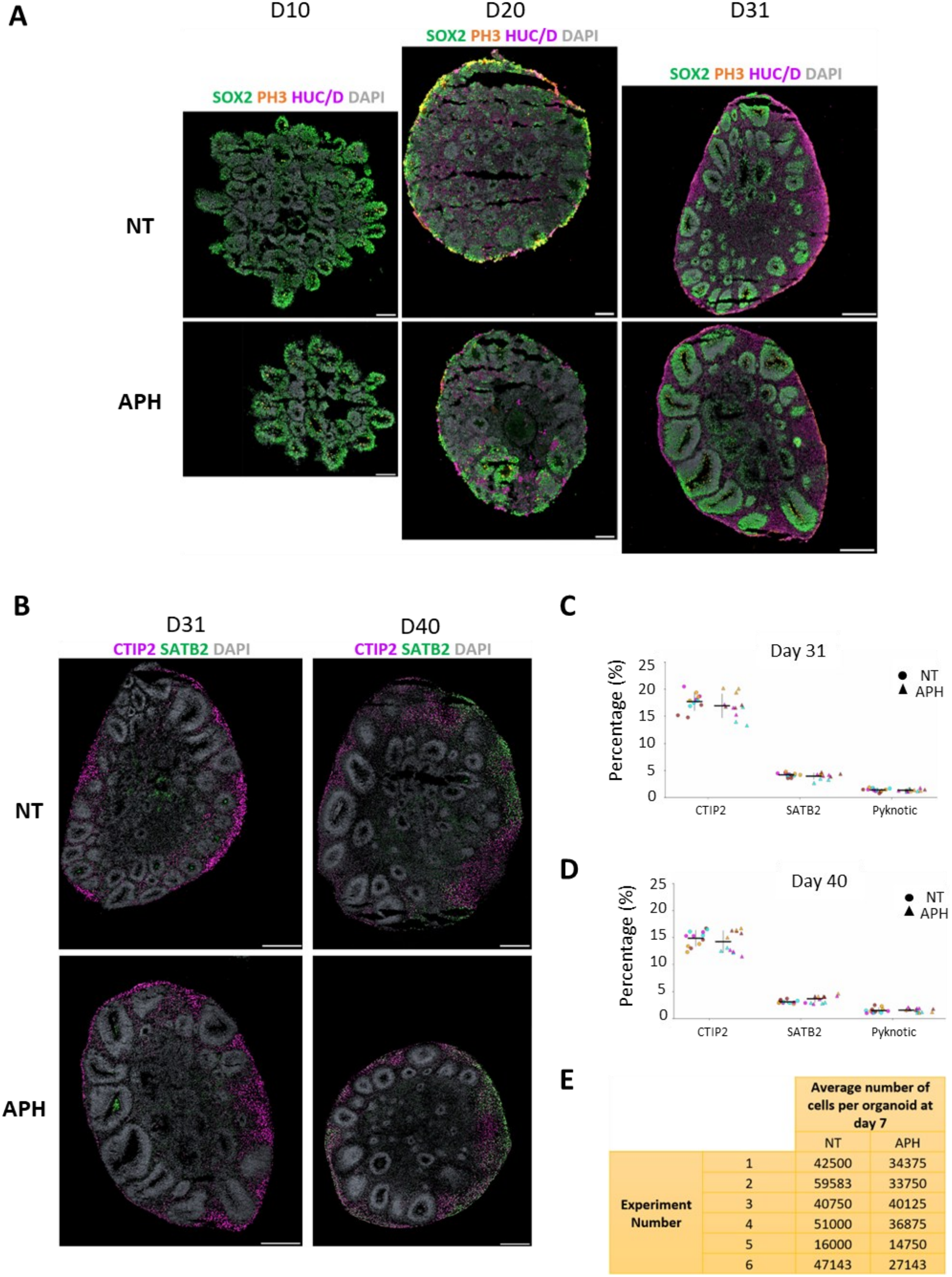
O**r**ganoids **develop normally following a 16-hour replicative stress induced between days 6 and 7. (A)** Labelling of day 10 (left), day 20 (middle) and day 31 (right) organoids, for untreated (top, NT) and aphidicolin treated (bottom, APH) organoids. Staining for neuronal precursors (SOX2, green), mitosis cells (PH3, orange) and neurons (HUC/D, magenta). Scale bar: 100 µm for D10 and D20 organoids and 300 µm for D31 organoids. **(B)** Labelling of day 31 (left) day 40 (right) organoids, for untreated (top, NT) and aphidicolin treated (bottom, APH) organoids. Staining for cortical markers: deep layer neurons appearing at day 40 (CTIP2, magenta) and upper layer neurons appearing at day 60 (SATB2, green). Scale bar: 300 µm. **(C)** and **(D)** Quantification of neuronal subtype markers at day 31 (C) and day 40 (D) in NT and APH-treated organoids. Dot plots (individual organoid) show the percentage of cells expressing the cortical neuronal markers CTIP2, SATB2, and pyknotic nuclei in NT organoids (circles) or after APH treatment (triangles). CTIP2 represent markers of deep-layer cortical neurons, whereas SATB2 labels upper-layer neurons. The proportion of pyknotic nuclei was quantified as an indicator of cell death. Each point colored represents an organoid (n=4 with 2 to 3 slices). **(E)** Average number of cells per organoid at day 7 for 6 individual experiments for NT or just after APH treatment. Organoids were dissociated and cells were counted using a cell counter. When organoids are treated with APH, they often present less cells than NT organoids at day 7.

**Supplementary Figure 3.**
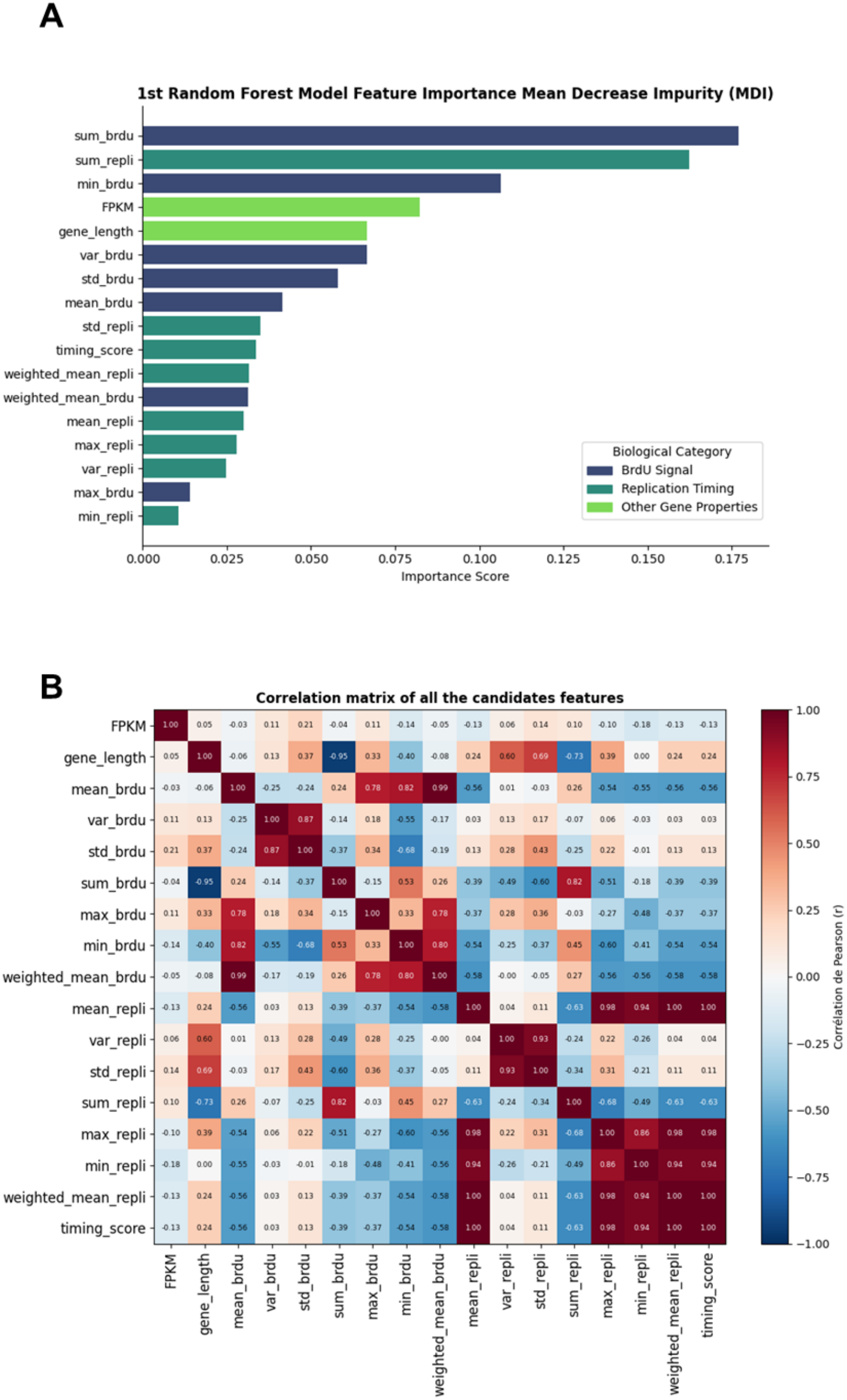
D**e**scription **of features implemented in the first Random Forest Model used to define the most predictive features. (A)** The horizontal bar plot displays the importance score of each feature used in the first Random Forest model, determined by the Mean Decrease Impurity (MDI) method. Features are ranked from most to least important for predicting pCFSs in cerebral organoids. Bars are color-coded based on the source data: features related to nascent replication (BrdU-seq, dark blue), replication timing (Repli-seq, teal) and other gene properties (FPKM or gene length, green). Input features include FPKM, gene length, and several statistical metrics derived from both the BrdU-seq log2(APH/NT) and merged Repli-seq profiles along the gene bodies: the mean, variance, standard deviation, sum (of all the bins in the gene body), minimum value, maximum value and weighted mean (lower the impact of extremities of the gene). **(B)** Matrix of correlation using the pairwise Spearman correlation coefficient between all 16 input features. The color scales from dark blue (strong negative correlation) to dark red (strong positive correlation). Values within the cells indicate the correlation coefficients.

**Supplementary Figure 4.**
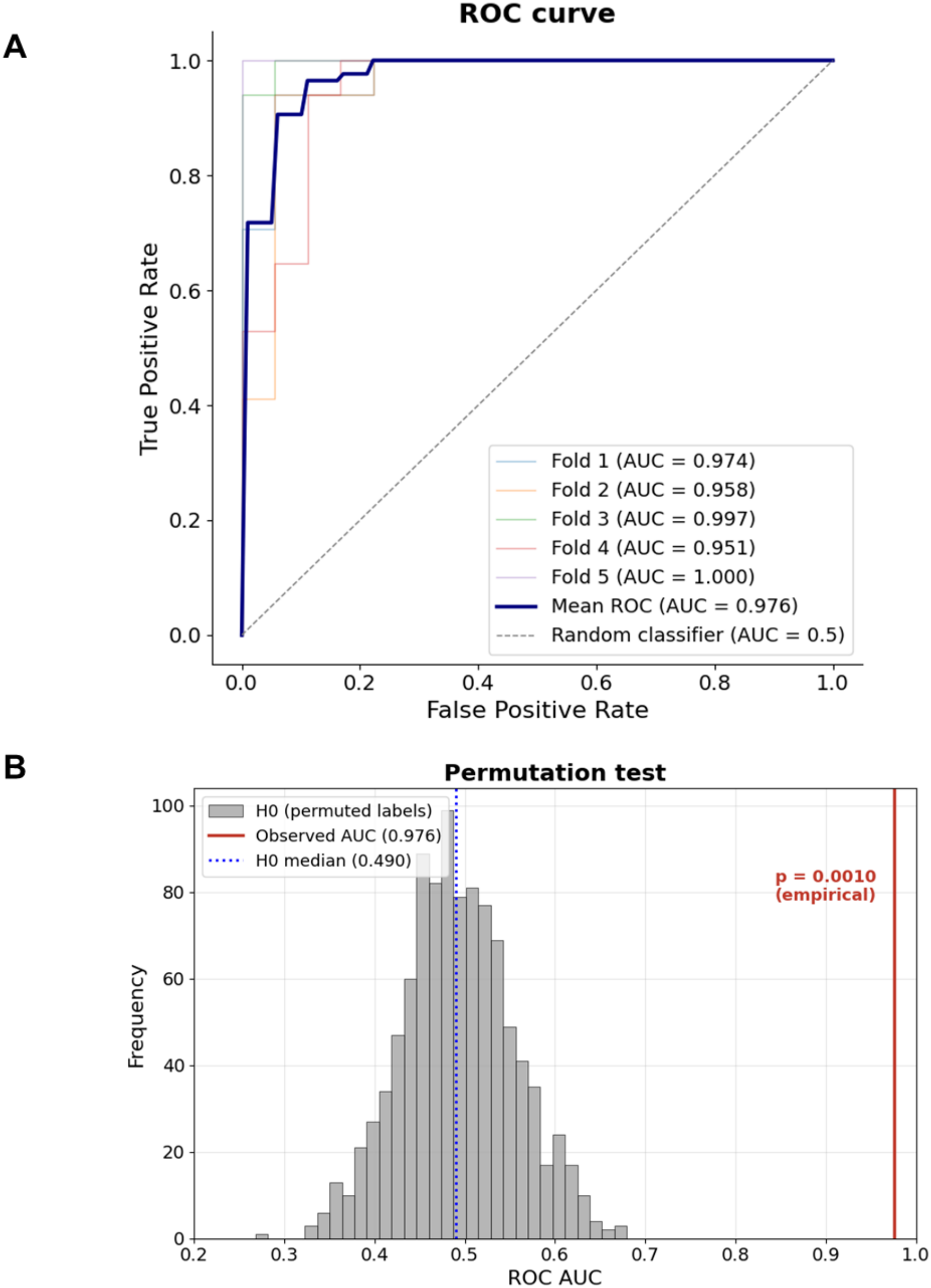
(A) Area under the ROC curve of the final Random Forest model across 5-fold cross-validation (mean AUC = 0.976 ± 0.02) with individual fold curves (thin lines) and the mean curve (blue line). **(B)** Permutation test on the final Random Forest model. Class labels were randomly shuffled 1000 times, the model was retrained and evaluated using the same 5-fold cross-validation scheme for each permutation. The distribution of AUC scores randomly generated is centered around 0.49 while the observed AUC of 0.976 was not reached by any permutation (p = 0.001). It confirms that the model performances reflect a biological signal rather than an artifact due to the dataset size.

**Supplementary Figure 5.**
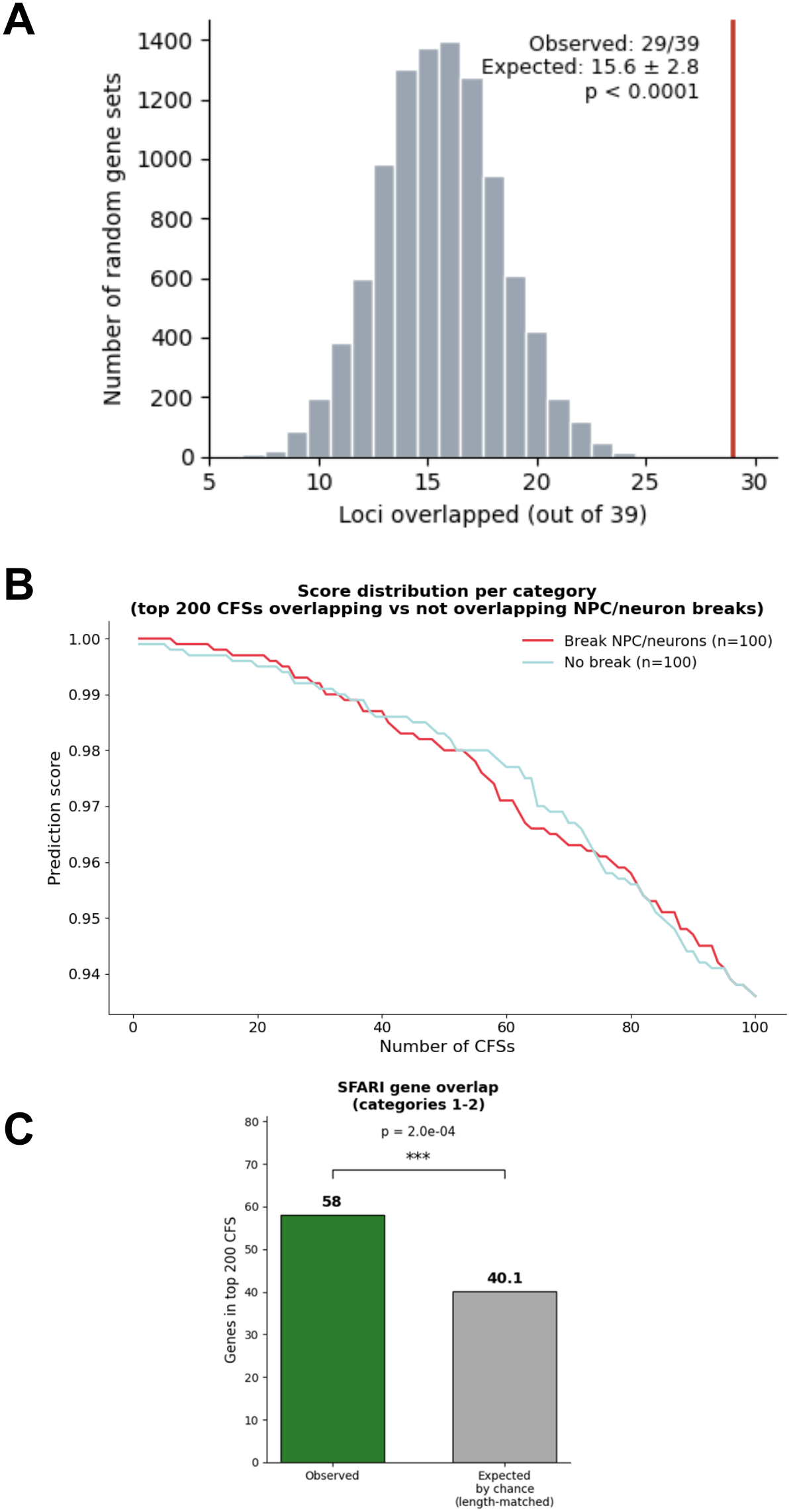
(A) Monte Carlo permutation test validating the enrichment of predicted CFS genes among lymphoblast loci exhibiting breaks (≥ 1% frequency, n = 39 loci). The observed number of loci containing at least one gene among the top 200 CFS ranked by the organoid-trained model, applied without retraining to lymphoblast data (red line), is compared with a null distribution generated from 10,000 random samples of 200 genes, matched for gene length and drawn among transcribed genes with FPKM > 0 (grey histogram). The p-value corresponds to the proportion of random samples that matched or exceeded the observed score (p < 0.0001). **(B)** Random Forest prediction score for the top 200 CFS, ranked separately within two categories: genes overlapping at least one recurrent break site (Wei et al., Corazzi et al., Wang et al., or Sun et al.; red, n = 100) are compared to genes with no such overlap (blue, n = 100). **(C)** Overlap of the top 200 CFS with genes of the SFARI Gene database, categories 1 and 2. 58/200 (29%) are SFARI genes (green bar), compared with the mean of 40.1 expected in 10,000 random sets of 200 genes individually matching each CFS for gene length (grey bar), drawn from long (> 200 kb) and transcribed (FPKM > 0) genes outside the top 200. Empirical p = 2 × 10⁻⁴ (Monte Carlo resampling).

**Supplementary Figure 6.**
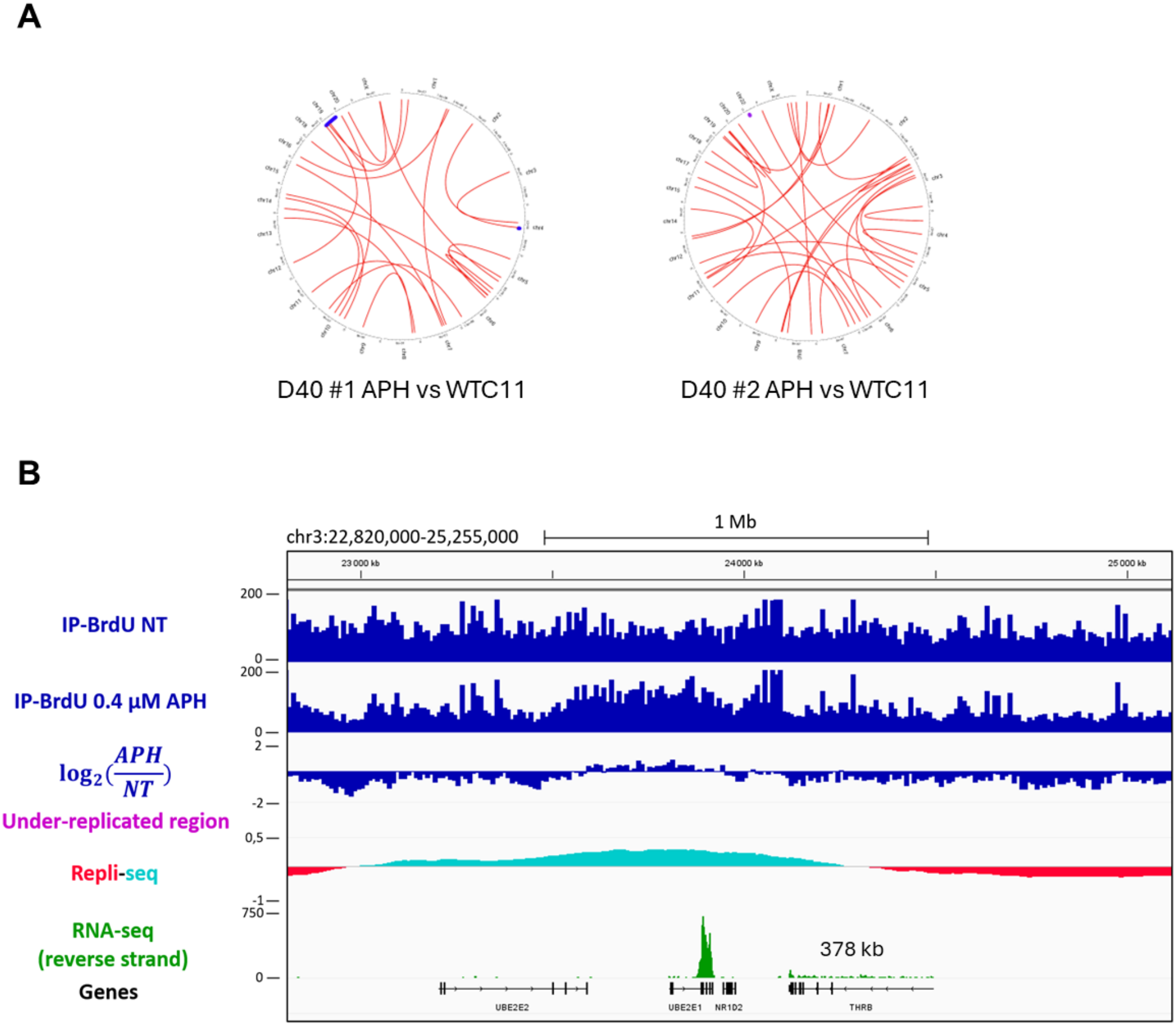
Visualisation of the long gene THRB in IGV. **(A)** Rearrangements in APH treated organoids compared to WTC11 iPS cells. Circos plots showing the rearrangements detected in APH treated organoids compared to WTC11 in D40 #1 and D40 #2 APH treated organoids. Red lines indicate translocations, blue bars deletions, green bars duplications and purple bars insertions. **(B)** IP-BrdU coverage and log₂(APH/NT) are shown in blue, URRs identified by gHMM in purple. Repli-seq profiles are red for late-replicating and light blue for early-replicating regions. Nascent RNA-seq on the reverse strand is shown in green and gene annotations in black. *THRB* is not a high ranked gene since it does not appear very late replicated, the BrdU signal under APH is not strongly under-replicated and the gene is not as expressed as the top-ranked genes.

**Supplementary Table 2.** Intersection between rearrangements identified in D40 organoids treated with APH (compared with WTC11) and CFSs. The type of rearrangement is indicated in the column “Structural variant at D40”. For translocations, the first coordinate corresponds to the position of the translocation in the gene, and the second coordinate to the region it is translocated with. CFSs are underlined in yellow and their ranking is indicated. Intersection with recurrent DNA break clusters (RDCs) identified in mouse (Wei et al., 2016, Wei et al., 2018, Corazzi et al., 2024) or human (Wang et al., 2020) NPCs or extremities of rearrangements identified in human neurons from a healthy post-mortem brain (Sun et al., 2024) are indicated.

|  | Structural variant at D40 | CFSs | CFS Ranking | RDCs (Mouse) | RDCs (Human) | Breaks (neurons) |
|---|---|---|---|---|---|---|
| D40 #1 APH vs WTC11 | Translocation G[chr6:19611445[ - ]chr5:175201349]T | LNC-LBCS | 57 |  |  |  |
|  | Translocation GT]chr3:65537174] - TA]chr4:74413775] |  | 1440 | MAGI1 |  |  |
|  | Translocation AT[chr5:135817988[ - ]chrX:109977469]TA |  | 55814 |  |  | SLC25A48 |
| D40 #2 APH vs WTC11 | Translocation [chr11:83566624[T - [chr2:236700991[T | DLG2 | 25 | DLG2 | DLG2 | DLG2 |
|  | Translocation [chr11:41225425[AT - [chr19:48332406[TT | LRRC4C | 1 | LRRC4C | LRRC4C | LRRC4C |
|  | Translocation A]chr1:57447956] - A]chr2:236439332] |  | 784 | DAB1 | DAB1 | DAB1 |
|  | Translocation ]chr5:36634380]T - T[chr12:9871127[ |  | 7233 | SLC1A3 |  |  |
|  | Translocation G]chr11:88892246] - A]chr14:94722766] |  | 381 |  |  | GRM5 |
|  | Translocation [chr3:24169730[A - [chr3:7779440[G |  | 2225 |  |  | THRB |
|  | Translocation TA[chr3:189695065[ - ]chr4:41853705]AC |  | 487 |  |  | TP63 |
|  | Translocation C[chr5:17236155[ - ]chr3:68152289]T |  | 9346 |  |  | BASP1 |
|  | Translocation A[chr12:125012807[ - ]chr1:114636394]G |  | 19347 |  |  | BRI3BP |
|  | Translocation A]chr1:92860626] - C]chr12:114818967] |  | 24073 |  |  | DIPK1A |
|  | Translocation ]chr2:12929457]A - A[chrX:118385192[ |  | 4004 |  |  | ENSG00000225649 |

| **top200_CFS_name** | **top200_CFS_id** | **prediction_score** | **mouse NPC** | **human NPC** |
|---|---|---|---|---|
| LRRC4C | ENSG00000148948 | 1 | X | X |
| NRXN1 | ENSG00000179915 | 1 | X |  |
| NAALADL2 | ENSG00000177694 | 1 | X |  |
| ROBO2 | ENSG00000185008 | 1 |  |  |
| CADM2 | ENSG00000175161 | 1 | X |  |
| CTNND2 | ENSG00000169862 | 1 | X | X |
| CHRM3 | ENSG00000133019 | 0,999 | X |  |
| ENSG00000286863 | ENSG00000286863 | 0,999 |  |  |
| CTNNA3 | ENSG00000183230 | 0,999 |  | X |
| NRG3 | ENSG00000185737 | 0,999 | X | X |
| COX10-DT | ENSG00000236088 | 0,999 |  |  |
| PIEZO2 | ENSG00000154864 | 0,999 |  |  |
| LINC01122 | ENSG00000233723 | 0,999 |  |  |
| MACROD2 | ENSG00000172264 | 0,999 | X | X |
| SLIT2 | ENSG00000145147 | 0,999 |  |  |
| PDE4D | ENSG00000113448 | 0,999 | X |  |
| SUPT3H | ENSG00000196284 | 0,999 |  |  |
| KLF12 | ENSG00000118922 | 0,998 |  |  |
| GABRB3 | ENSG00000166206 | 0,998 | X |  |
| EPHB1 | ENSG00000154928 | 0,998 |  |  |
| PRKN | ENSG00000185345 | 0,998 |  |  |
| GNAI1 | ENSG00000127955 | 0,998 |  |  |
| NLGN4X | ENSG00000146938 | 0,998 |  |  |
| ARHGAP42 | ENSG00000165895 | 0,997 |  |  |
| DLG2 | ENSG00000150672 | 0,997 | X | X |
| GABRG3 | ENSG00000182256 | 0,997 | X |  |
| CDH8 | ENSG00000150394 | 0,997 |  |  |
| CTNNA2 | ENSG00000066032 | 0,997 | X | X |
| GULP1 | ENSG00000144366 | 0,997 |  |  |
| TAFA5 | ENSG00000219438 | 0,997 |  |  |
| RSRC1 | ENSG00000174891 | 0,997 |  |  |
| LDB2 | ENSG00000169744 | 0,997 |  |  |
| ASCC3 | ENSG00000112249 | 0,997 |  |  |
| MAGI2 | ENSG00000187391 | 0,997 | X | X |
| PUDP | ENSG00000130021 | 0,997 |  |  |
| USP9Y | ENSG00000114374 | 0,997 |  |  |
| FER | ENSG00000151422 | 0,996 |  |  |
| ARL15 | ENSG00000185305 | 0,996 |  |  |
| DOCK4 | ENSG00000128512 | 0,996 |  |  |
| ELMO1 | ENSG00000155849 | 0,996 |  |  |
| ADAM22 | ENSG00000008277 | 0,996 |  |  |
| MMP16 | ENSG00000156103 | 0,996 |  |  |
| TMTC1 | ENSG00000133687 | 0,995 |  |  |
| DCC | ENSG00000187323 | 0,995 | X | X |
| LINC03051 | ENSG00000239268 | 0,995 |  |  |
| SUMF1 | ENSG00000144455 | 0,995 |  |  |
| FBXL7 | ENSG00000183580 | 0,995 |  |  |
| TTTY14 | ENSG00000176728 | 0,995 |  |  |
| ESRRG | ENSG00000196482 | 0,994 |  |  |
| TMEM182 | ENSG00000170417 | 0,994 |  |  |
| CCDC102B | ENSG00000150636 | 0,993 |  |  |
| NLGN1 | ENSG00000169760 | 0,993 | X |  |
| DIAPH2 | ENSG00000147202 | 0,993 | X |  |
| KCNT2 | ENSG00000162687 | 0,992 |  |  |
| GPHN | ENSG00000171723 | 0,992 | X |  |
| SATB1-AS1 | ENSG00000228956 | 0,992 |  |  |
| LNC-LBCS | ENSG00000228412 | 0,992 |  |  |
| POT1-AS1 | ENSG00000224897 | 0,992 |  |  |
| FGF13 | ENSG00000129682 | 0,992 |  |  |
| SCFD2 | ENSG00000184178 | 0,991 |  |  |
| CACNA2D1 | ENSG00000153956 | 0,991 |  |  |
| UTY | ENSG00000183878 | 0,991 |  |  |
| SETBP1 | ENSG00000152217 | 0,99 |  |  |
| GBE1 | ENSG00000114480 | 0,99 |  |  |
| MAD2L1-DT | ENSG00000250938 | 0,99 |  |  |
| ENSG00000291338 | ENSG00000291338 | 0,99 |  |  |
| RIMS2 | ENSG00000176406 | 0,99 |  |  |
| GALNT13 | ENSG00000144278 | 0,989 |  |  |
| MBNL1 | ENSG00000152601 | 0,989 |  |  |
| RBMS3 | ENSG00000144642 | 0,989 | X |  |
| KCNN2 | ENSG00000080709 | 0,989 |  |  |
| GRIK2 | ENSG00000164418 | 0,989 | X |  |
| IL1RAPL1 | ENSG00000169306 | 0,989 | X | X |
| NEGR1 | ENSG00000172260 | 0,987 | X | X |
| PLXDC2 | ENSG00000120594 | 0,987 |  |  |
| PPFIA2 | ENSG00000139220 | 0,987 |  |  |
| ENSG00000261553 | ENSG00000261553 | 0,987 |  |  |
| PCLO | ENSG00000186472 | 0,987 |  |  |
| FMN2 | ENSG00000155816 | 0,986 |  |  |
| LINC00598 | ENSG00000215483 | 0,986 |  |  |
| ASIC2 | ENSG00000108684 | 0,986 |  |  |
| KIAA0825 | ENSG00000185261 | 0,986 |  |  |
| ENSG00000253553 | ENSG00000253553 | 0,986 |  |  |
| PSD3 | ENSG00000156011 | 0,986 |  |  |
| METTL15 | ENSG00000169519 | 0,985 |  |  |
| PIBF1 | ENSG00000083535 | 0,985 |  |  |
| CBLB | ENSG00000114423 | 0,985 |  |  |
| VPS13B | ENSG00000132549 | 0,985 |  |  |
| HDAC2-AS2 | ENSG00000228624 | 0,984 |  |  |
| LINC01414 | ENSG00000253554 | 0,984 |  |  |
| RABGAP1L | ENSG00000152061 | 0,983 |  |  |
| ACSS3 | ENSG00000111058 | 0,983 |  |  |
| GPC6 | ENSG00000183098 | 0,983 | X | X |
| KIF16B | ENSG00000089177 | 0,983 |  |  |
| SGO1-AS1 | ENSG00000231304 | 0,983 |  |  |
| MMADHC-DT | ENSG00000231969 | 0,982 |  |  |
| ENSG00000228999 | ENSG00000228999 | 0,982 |  |  |
| CMSS1 | ENSG00000184220 | 0,982 |  |  |
| PCDH7 | ENSG00000169851 | 0,982 | X |  |
| GRIA4 | ENSG00000152578 | 0,981 |  |  |
| HMCN1 | ENSG00000143341 | 0,98 |  |  |
| CACNB2 | ENSG00000165995 | 0,98 |  |  |
| KIAA1217 | ENSG00000120549 | 0,98 |  |  |
| KCNH5 | ENSG00000140015 | 0,98 |  |  |
| LSAMP | ENSG00000185565 | 0,98 | X | X |
| ANTXR2 | ENSG00000163297 | 0,98 |  |  |
| WDR27 | ENSG00000184465 | 0,98 |  |  |
| SYNE1 | ENSG00000131018 | 0,98 |  |  |
| PCAT1 | ENSG00000253438 | 0,98 |  |  |
| TRPS1 | ENSG00000104447 | 0,98 |  |  |
| COL11A1 | ENSG00000060718 | 0,979 |  |  |
| PDE10A | ENSG00000112541 | 0,979 | X |  |
| DOCK1 | ENSG00000150760 | 0,978 | X |  |
| PRDM5 | ENSG00000138738 | 0,978 |  |  |
| STARD4-AS1 | ENSG00000246859 | 0,977 |  |  |
| LINC02241 | ENSG00000251629 | 0,977 |  |  |
| STS | ENSG00000101846 | 0,977 |  |  |
| NDST4 | ENSG00000138653 | 0,976 |  |  |
| ANK3 | ENSG00000151150 | 0,975 |  |  |
| LMO7 | ENSG00000136153 | 0,975 |  |  |
| DPP10 | ENSG00000175497 | 0,975 | X |  |
| FRAS1 | ENSG00000138759 | 0,974 |  |  |
| NALF1 | ENSG00000204442 | 0,971 |  |  |
| BACH1 | ENSG00000156273 | 0,971 |  |  |
| UTRN | ENSG00000152818 | 0,971 | X |  |
| ZNF407 | ENSG00000215421 | 0,97 |  |  |
| PAM | ENSG00000145730 | 0,97 |  |  |
| SYT1 | ENSG00000067715 | 0,969 |  |  |
| MIR924HG | ENSG00000267374 | 0,969 |  |  |
| PPP3CA | ENSG00000138814 | 0,969 |  |  |
| EPHA7 | ENSG00000135333 | 0,969 |  |  |
| PRKD1 | ENSG00000184304 | 0,967 |  |  |
| ITPR1 | ENSG00000150995 | 0,967 |  |  |
| GRID2 | ENSG00000152208 | 0,967 | X |  |
| PCDH15 | ENSG00000150275 | 0,966 | X | X |
| DPH6 | ENSG00000134146 | 0,966 |  |  |
| FAM13A | ENSG00000138640 | 0,966 |  |  |
| PKIB | ENSG00000135549 | 0,966 |  |  |
| OTUD7A | ENSG00000169918 | 0,965 |  |  |
| RBFOX1 | ENSG00000078328 | 0,965 | X | X |
| KCNS3 | ENSG00000170745 | 0,964 |  |  |
| TOX | ENSG00000198846 | 0,964 |  |  |
| LINC01376 | ENSG00000236204 | 0,963 |  |  |
| LMCD1-AS1 | ENSG00000227110 | 0,963 |  |  |
| ENSG00000285713 | ENSG00000285713 | 0,963 |  |  |
| FGF12 | ENSG00000114279 | 0,962 | X |  |
| ADGRB3 | ENSG00000135298 | 0,962 | X |  |
| LINC03077 | ENSG00000281566 | 0,962 |  |  |
| NBEA | ENSG00000172915 | 0,961 | X |  |
| SUGCT | ENSG00000175600 | 0,961 |  |  |
| RIMBP2 | ENSG00000060709 | 0,96 |  |  |
| TRPC4 | ENSG00000133107 | 0,96 |  |  |
| LPP | ENSG00000145012 | 0,959 | X | X |
| FUT9 | ENSG00000172461 | 0,959 |  |  |
| NALCN | ENSG00000102452 | 0,958 |  |  |
| GRIN2A | ENSG00000183454 | 0,958 |  |  |
| LINGO2 | ENSG00000174482 | 0,958 |  | X |
| DTNA | ENSG00000134769 | 0,957 |  |  |
| APP | ENSG00000142192 | 0,957 |  |  |
| ENSG00000254186 | ENSG00000254186 | 0,956 |  |  |
| KCND2 | ENSG00000184408 | 0,956 |  |  |
| EYA1 | ENSG00000104313 | 0,956 |  |  |
| ENSG00000285280 | ENSG00000285280 | 0,954 |  |  |
| ATRNL1 | ENSG00000107518 | 0,954 |  |  |
| HS3ST4 | ENSG00000182601 | 0,953 |  |  |
| LDLRAD4 | ENSG00000168675 | 0,953 |  |  |
| PTPRK | ENSG00000152894 | 0,953 | X |  |
| PLD5 | ENSG00000180287 | 0,951 |  |  |
| HS6ST3 | ENSG00000185352 | 0,951 |  |  |
| CAMK4 | ENSG00000152495 | 0,951 |  |  |
| DGKB | ENSG00000136267 | 0,951 | X |  |
| ENSG00000260658 | ENSG00000260658 | 0,95 |  |  |
| ENSG00000251600 | ENSG00000251600 | 0,949 |  |  |
| ADGRL3 | ENSG00000150471 | 0,948 | X |  |
| EPM2A | ENSG00000112425 | 0,948 |  |  |
| NLGN4Y | ENSG00000165246 | 0,948 |  |  |
| NCKAP5 | ENSG00000176771 | 0,947 | X | X |
| C1QTNF7-AS1 | ENSG00000249252 | 0,946 |  |  |
| AFF3 | ENSG00000144218 | 0,945 |  |  |
| ZNF385D | ENSG00000151789 | 0,945 |  |  |
| TBCK | ENSG00000145348 | 0,945 |  |  |
| LINC01515 | ENSG00000228065 | 0,944 |  |  |
| VRK2 | ENSG00000028116 | 0,944 |  |  |
| PDE4B | ENSG00000184588 | 0,942 |  |  |
| LRRTM4 | ENSG00000176204 | 0,942 |  |  |
| SLC35F1 | ENSG00000196376 | 0,942 |  |  |
| AGBL4 | ENSG00000186094 | 0,941 | X |  |
| SEMA5A | ENSG00000112902 | 0,941 |  |  |
| BBS9 | ENSG00000122507 | 0,941 |  |  |
| TUSC3 | ENSG00000104723 | 0,941 |  |  |
| LINC00882 | ENSG00000242759 | 0,939 |  |  |
| HULC | ENSG00000285219 | 0,939 |  |  |
| TMTC2 | ENSG00000179104 | 0,938 |  |  |
| ITPR2 | ENSG00000123104 | 0,938 |  |  |
| LARGE1 | ENSG00000133424 | 0,938 | X |  |
| ENSG00000288075 | ENSG00000288075 | 0,938 |  |  |
| PDE3A | ENSG00000172572 | 0,937 |  |  |
| SNTB1 | ENSG00000172164 | 0,937 |  |  |
| SPAG16 | ENSG00000144451 | 0,936 |  |  |
| IMMP2L | ENSG00000184903 | 0,936 | X |  |
|  |  |  | X |  |
| X |  |  | X |  |
|  | 2 |  | X |  |
|  |  |  | X |  |
| X |  |  | X |  |
|  | 2 |  |  |  |
|  |  | X | X |  |
|  | 3 |  |  |  |
|  | 2 |  |  |  |
|  | 2 |  |  |  |
|  | 1 |  |  |  |
|  | 2 |  | X |  |
| X |  |  |  |  |
| X |  |  | X |  |
| X | 3 |  |  |  |
|  | 2 |  |  |  |
|  | 3 |  |  |  |
| X | 2 |  |  |  |
|  | 2 |  | X |  |
|  | 2 |  |  |  |
| X |  |  |  |  |
| X |  |  |  |  |
| X |  |  |  |  |
|  | 2 |  |  |  |
|  | 2 |  |  |  |
|  |  |  | X |  |
| X |  |  | X |  |
|  | 1 |  |  |  |
| X |  |  |  |  |
|  |  | X |  |  |
| X |  |  |  |  |
| X |  |  |  |  |
|  | 2 |  | X |  |
|  |  |  | X |  |
| X |  |  | X |  |
|  | 2 |  | X |  |
|  |  |  | X |  |
| X |  |  | X |  |
|  | 2 |  |  |  |
|  |  | X | X |  |
|  | 3 |  |  |  |
|  | 2 |  |  |  |
|  | 2 |  |  |  |
|  | 1 |  |  |  |
|  | 2 |  | X |  |
| X |  |  |  |  |
| X |  |  | X |  |
| X | 3 |  |  |  |
|  | 2 |  |  |  |
|  | 3 |  |  |  |
| X | 2 |  |  |  |
|  | 2 |  | X |  |
|  | 2 |  |  |  |
| X |  |  |  |  |
| X |  |  |  |  |
| X |  |  |  |  |
|  | 2 |  |  |  |
|  | 2 |  |  |  |
|  |  |  | X |  |
| X |  |  | X |  |
|  | 1 |  |  |  |
| X |  |  |  |  |
|  |  | X |  |  |
| X |  |  |  |  |
| X |  |  |  |  |
|  | 2 |  | X |  |
| X |  |  |  |  |
|  |  |  | X |  |
| X |  |  |  |  |
|  |  |  | X |  |
| X |  |  |  |  |
|  |  |  | X |  |
|  | 2 |  |  |  |
| X |  |  |  |  |
|  | 3 |  |  |  |
| X |  |  |  |  |
| X | 2 |  |  |  |
| X |  |  |  |  |
|  |  |  | X |  |
| X |  |  |  |  |
|  | 2 |  |  |  |
|  |  |  | X |  |
|  |  |  | X |  |
| X |  |  |  |  |
|  | 1 |  | X |  |
| X | 2 |  |  |  |
| X |  |  |  |  |
| X |  |  |  |  |
| X |  |  |  |  |
| X |  |  |  |  |
| X | 1 |  |  |  |
|  |  |  | X |  |
|  | 3 |  |  |  |
|  | 1 |  |  |  |
|  | 2 |  |  |  |
|  | 2 |  |  |  |
|  | 2 |  | X |  |
| X |  |  |  |  |
| X |  | X |  |  |
| X | 2 |  |  |  |
| X | 2 |  |  |  |
| X | 2 |  | X |  |
| X |  |  | X |  |
| X |  |  |  |  |
| X |  |  |  |  |
| X |  |  |  |  |
| X |  |  |  |  |
|  | 1 |  |  |  |
| X |  |  |  |  |
| X | 3 |  |  |  |
| X |  |  |  |  |
|  | 1 |  |  |  |
| X |  |  | X |  |
| X |  |  | X |  |
|  | 2 |  |  |  |
| X |  |  | X |  |
| X |  |  |  |  |
| X |  |  |  |  |
| X |  |  |  |  |
| X | 2 |  |  |  |
| X |  |  | X |  |
|  |  |  | X |  |
| X |  |  |  |  |
|  | 2 |  |  |  |
| X | 2 |  |  |  |
| X |  |  |  |  |
| X |  |  |  |  |
| X | 1 |  |  |  |
|  |  |  | X |  |
|  |  |  | X |  |
|  |  |  | X |  |
| X |  |  |  |  |
|  | 2 |  |  |  |
|  | 2 |  |  |  |
| X |  |  |  |  |
| X |  |  |  |  |
| X |  |  |  |  |
| X |  |  |  |  |
| X | 2 |  | X |  |

## Notes

### Competing Interest Statement

The authors have declared no competing interest.

